# Otoacoustic Suppression Probes the Origin of Directional Asymmetries in Swept-Frequency Masking

**DOI:** 10.64898/2026.12.29.777344

**Authors:** William B. Salloom, Karolina K. Charaziak, Christopher A. Shera

**Affiliations:** Caruso Department of Otolaryngology, University of Southern California, Los Angeles, California 90033, USA

## Abstract

Sounds whose instantaneous frequency sweeps upwards over time can be strikingly more effective at masking tonal or speech-like signals than sounds whose frequency sweeps downwards. The behavioral literature generally attributes the masking difference to cochlear traveling-wave dispersion—the phase curvature of the cochlear filters interacts with sweep direction to produce direction-dependent modulations of the waveform envelope on the basilar membrane. Although the story is buttressed by model calculations, and by measurements of basilar-membrane motion in laboratory animals, the evidence supporting a controlling role for dispersion in human swept-frequency masking is limited and indirect. Furthermore, other plausible and more central mechanisms for conferring directional-dependence on neural and behavioral responses have been identified. Here, to test for the influence of dispersion and mechanical suppression on behavioral masking, we combined psychophysical experiments involving Schroeder-phase harmonic complexes with measurements of the modulation of tone-evoked otoacoustic emissions produced by the same swept-frequency stimuli. In both the behavioral masking and otoacoustic suppression experiments, varying the sweep rate (in oct/s) yields similar directional tuning curves, defined as the appropriate ratio (difference in dB) of the responses to upwards and downwards sweeps. For both masking and suppression, the directional tuning curves manifest a non-monotonic, bell-shaped form that peaks at characteristic sweep rates that depend on test frequency (1 or 4 kHz) and are well predicted by independent otoacoustic estimates of the cochlear dispersion rate. Although some important differences emerge, our findings imply that the directional tuning of behavioral masking and otoacoustic suppression share common peripheral mechanisms closely related to mechanical dispersion in the cochlea.

## I. Introduction

Swept tones and other acoustic waveforms whose instantaneous frequencies vary rapidly with time are ubiquitous in speech, music, and a diversity of natural sounds. Many animals utilize frequency-modulated (FM), swept-frequency signals for vocal communication. In human speech, for example, sweep-like formant transitions convey articulatory cues critical for speech perception (Delattre *et al*., 1955a; Liberman *et al*., 1967; Lindblom and Studdert-Kennedy, 1967; Schouten, 1985). Indeed, changes in sweep rate or direction can alter the identification of phonemes (Lehiste and Peterson, 1961; Holbrook and Fairbanks, 1962). Dynamic frequency changes also contribute to suprasegmental aspects of human auditory perception, including intonation and prosody in speech, as well as melodic and prosodic structure in music (Lehiste, 1970; Ladd, 2008; Liu *et al*., 2010; Patel, 2010). A wide variety of other animals—including echolocating bats, mice, frogs, songbirds, and non-human primates (Agamaite *et al*., 2015; Holy and Guo, 2005; Kroodsma and Miller, 1996; Narins *et al*., 2004; Schitzler and Kalko, 2001)—also rely on FM vocalizations for the activities of daily life, including communication, acoustic navigation, and foraging. Understanding how the auditory system shapes, analyzes, and perceives these sounds is critical for models of hearing and its dysfunction.

Behavioral studies that measure the audibility of a test signal presented together with a competing frequency sweep—typically constructed as a so-called “Schroeder-phase harmonic complex” (Schroeder, 1970)—show that the masking (reduction in audibility) depends strongly on sweep direction (Smoorenburg and Coninx, 1980; Smith *et al*., 1986; Kohlrausch and Sander, 1995).^1^ In particular, a competing sound whose frequency sweeps upward (i.e., from low frequency to high) is generally much more effective at masking the signal than the time-reversed but otherwise identical sound whose frequency sweeps downward. Fully understanding how these puzzling masking level differences arise—and whether and how they might provide an adaptive benefit to the listener—remains an enduring question in auditory neuroscience.

Sensitivity to sweep direction is analogous to the directional selectivity well known in the visual system, where direction-selective neurons give larger responses to motion in some preferred direction than in its opposite (Hubel, 1959). In the auditory system, neural populations sensitive to sweep rate and direction have been identified at multiple levels (Schreiner *et al*., 1983; Tian and Rauschecker, 1994; Recio, 2001; Fuzessery *et al*., 2006; Trujillo *et al*., 2011; Steenken *et al*., 2022), and network or synaptic mechanisms that underlie the upward-downward masking differences are not difficult to imagine (Skorheim *et al*., 2014; Tabas and Kriegstein, 2021). For example, a population of coincidence detectors receiving cross-frequency projections from multiple tonotopic locations via a network of delay lines could readily confer directional dependence on neural responses to swept tones. Octopus cells in the mammalian cochlear nucleus manifest a pronounced selectivity to sweep direction that emerges from rather less baroque biophysical mechanisms. In these cells, models suggest that sensitivity to sweep direction arises via temporal interactions between intrinsic membrane conductances and the activation sequence of clustered excitatory synaptic inputs (Lu *et al*., 2022; Mitchell and Carney, 2024).

In the behavioral if not the neuroscience literature the psychophysical masking differences are generally presumed to originate in more peripheral mechanisms, typically involving cochlear traveling-wave dispersion (i.e., the phase curvature of the cochlear filters). Upward sweeps are said to augment the natural temporal spreading effects produced by cochlear dispersion—resulting in sweep responses that ring longer, hindering detection of the tone. By contrast, downward sweeps counteract the dispersion, producing temporally compact (“time-compressed”) responses that, by empowering detection strategies colloquially referred to as “listening in the dips,” become less effective at masking the tone (Smith *et al*., 1986; Kohlrausch and Sander, 1995; Oxenham and Dau, 2001b, 2004). The hypothesized effects of cochlear dispersion on mechanical response waveforms are supported both by model calculations (Smith *et al*., 1986; Kohlrausch and Sander, 1995; Oxenham and Dau, 2001a) and by measurements of basilar-membrane motion in laboratory animals (Recio and Rhode, 2000; Summers *et al*., 2003; Charaziak, 2026). Mechanical measurements are unavailable in humans, but the psychophysical finding that downsweeps produce more complex masking-period patterns for short signals than do upsweeps (Kohlrausch and Sander, 1995) provides indirect evidence for a role for dispersion-related modulation of the response waveform.

Elucidating the origin of directional effects in masking requires experiments designed to constrain the profusion of possible central and peripheral mechanisms. Currently, even response features as basic as the sweep-rate tuning of the effect, and its relationship to possible neural and mechanical processes, remain poorly characterized. Much of the challenge, of course, lies in the difficulty of performing invasive studies in humans. However, recent measurements characterizing the effects of traveling-wave dispersion on cochlear suppression—whereby the mechanical response to one signal is reduced by the presence of another (Ruggero *et al*., 1992)—provide a means of pursuing the issue (Charaziak, 2026). The study employed optical coherence tomography (OCT) in the mouse to demonstrate that cochlear dispersion, acting via its dilating and contracting effects on the response waveform, causes the nonlinear suppression produced by frequency sweeps to depend on both sweep rate (i.e., the speed of frequency change) and direction. Upward-downward differences in the observed strength of mechanical suppression can therefore serve as a probe for the influence of dispersion. Although OCT remains difficult to apply to the living human cochlea, the strength of mechanical suppression can be assayed noninvasively using otoacoustic emissions (OAE). In this paper we combine behavioral and otoacoustic measurements to characterize the rate tuning of both masking and suppression, thereby providing a test of the role of traveling-wave dispersion in shaping the directional dependence of human behavioral masking. If dispersion plays a principal, causal role, we hypothesize that behavioral masking and otoacoustic suppression will manifest a similar dependence on sweep rate and direction.^2^

### A. Estimating the dispersion rate

We hypothesized that sweep rate (e.g., in oct/s) would be an important parameter for both the design and the interpretation of the experiments (Smoorenburg and Coninx, 1980; Shera, 2024). In particular, we expected that any upward/downward suppression and/or masking differences would approach zero at both extremely slow and extremely fast sweep rates. As their rate slows to zero, frequency sweeps come to resemble pure tones, and meaningful distinctions between up and down are lost. At the other rate extreme, sweeps become click-like—all frequencies presented simultaneously—and, here too, directional distinctions must disappear. Presumably, the largest and most telling differences occur at intermediate rates, perhaps peaking near some characteristic rate, about which the effect might be said to be tuned. Since there is a vast territory to explore between 0 and *∞*, we sought a rough initial (and, ideally, independent) estimate of where to focus our attention. Although Schroeder-phase masking experiments have previously been used to estimate the phase curvature of human cochlear filters (Oxenham and Dau, 2001b)—and so it might seem natural to start there—these estimates assume the very thing we wish to test—namely, that the directional differences in behavioral masking provide a measure of cochlear dispersion. Following Charaziak (2026), we employ the frequency modulations (or glides) reported in both auditory-nerve and basilar-membrane responses to acoustic clicks (e.g., Carney *et al*., 1999; Shera, 2001). The glide represents a change over time in the instantaneous frequency of oscillation of the response waveform, and its average rate of change at a given cochlear location (i.e., the mean “glide slope” at a given characteristic frequency or CF) provides a measure of the local “dispersion rate” expressible in octaves per second. The dispersion rate sets a natural comparison scale for determining whether a given sweep rate should be considered “fast” or “slow” when looking for directional effects (cf. Shera, 2024).

Estimating the local dispersion rate (here denoted *d̂*, in oct/s) using a simple ansatz (see Appendix) and expressing the result in terms of measurable quantities yields

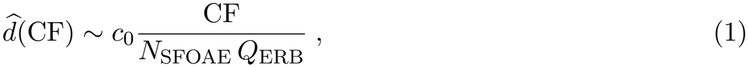

where *c*_0_ is a proportionality factor, *N*_SFOAE_(CF) is stimulus-frequency OAE phase-gradient delay at frequency CF (expressed in periods of the emission frequency), and *Q*_ERB_ = CF/ERB, with ERB(CF) being the equivalent rectangular bandwidth. Rough but plausible guesstimates yield *c*_0_ values in the range *c*_0_ ∼ 4.9–14.7 (see Appendix). An identical formula (with *c*_0_ = 8/(√π ln 2) *≈* 6.5) was obtained previously when estimating the group velocity of the traveling wave at its peak (Shera, 2024). When evaluated using published estimates of the sharpness of human cochlear tuning (Shera *et al*., 2002, 2010) obtained from measurements of SFOAE delay (Shera and Guinan, 2003), Eq. (1) implies that one might reasonably expect the human dispersion rate *d̂* to be roughly 35–105 oct/s at the 1 kHz place. As detailed below, the data collected here enable us to test and refine this initial estimate.

## II. Methods

### A. Subjects

All measurements were approved by the Institutional Review Board at the University of Southern California (protocol HS-16-00533); informed constent was obtained from all subjects. Twenty normal-hearing human subjects (5♂, 15♀) aged 19–62 years (median 23, mean 28.7) satisfied our screening criteria and contributed to the study. We sought to characterize the dependence on sweep rate and direction in separate otoacoustic and behavioral experiments, each performed at two different test frequencies chosen to probe mid- and and high-frequency regions of the cochlea (∼1 and ∼4 kHz, respectively). Table I gives the number of subjects who completed each combination of experimental conditions. Initially, we had hoped to obtain all 2 × 2 combinations in every subject, but the behavioral experiments proved time consuming and only four subjects completed the entire set. Indeed, the number of subjects completing {1, 2, 3, 4*}* of the experimental combinations was {6, 8, 2, 4*}*, respectively. All participating subjects had healthy middle-ear function (Type-A tympanograms; Tympstar, Grayson-Stadler, Eden Prairie, MN) and clinically normal pure-tone hearing thresholds (≤ 15 dB HL) from 0.25–8 kHz (GSI 61, Grayson-Stradler, Eden Prairie, MN). In the tested ear, thresholds averaged 3.6 (*±*5 SD) and 5 (±5.7 SD) dB HL near 1 and 4 kHz, respectively. In addition, we required that subjects have measurable (≥ 6 dB SNR) stimulus-frequency OAEs (SFOAEs) from 0.75–6 kHz (probe level of 40 dB FPL, forward-pressure level). All behavioral and otoacoustic measurements were performed in a double-walled, sound-attenuating booth.

**Table I:** The number of subjects completing each combination of experimental conditions. The letters “M” and “S” stand for “behavioral masking” and “otoacoustic suppression”, respectively, and the @ notation identifies the nominal value of the test frequency (in kHz). Thus, “M@1” refers to the behavioral experiment at 1 kHz.

|  | M@1 | M@4 | S@1 | S@4 |
|---|---|---|---|---|
| M@1 | 12 | 5 | 9 | 6 |
| M@4 |  | 9 | 4 | 9 |
| S@1 |  |  | 13 | 5 |
| S@4 |  |  |  | 10 |

The OAE screening measurements were used to select the subject-specific test frequencies (*f*_test_) employed in subsequent experiments. In each subject, test frequencies were chosen to match the frequency of the largest SFOAE spectral peak located within 0.5 kHz of the desired target frequencies (1 and 4 kHz). Candidate test frequencies within 0.25 kHz of an identified spontaneous OAE (SOAE) were excluded.

### B. Schroeder-phase harmonic complexes

We used Schroeder-phase complexes as both behavioral maskers and otoacoustic suppressors. These signals are periodic, band-limited tone complexes consisting of multiple harmonic frequency components of equal amplitude but systematically varying starting phase. When summed, they yield a series of repeating linear frequency sweeps (Schroeder, 1970). The starting phase of the *n*^th^ harmonic component is given by *πn*(*n* + 1)*C/N*, where *N* is the total number of components and −1 *≤ C ≤* 1 is a curvature parameter (Mehrgardt and Schroeder, 1983; Lentz and Leek, 2001). The magnitude of *C* controls the duty cycle (and thus the temporal envelope) of the sweep and the sign determines its direction: positive values (*C >* 0) produce downward sweeps; negative values (*C <* 0) produce upward sweeps.^3^ To achieve a relatively flat temporal envelope (duty cycle of 100%), we restricted our measurements to curvature values *C* = ±1.

The sweep repetition period is the reciprocal of the harmonic spacing (*Δf*_0_). Thus, if the *N* harmonic components span a bandwidth BW = (*N −* 1)*Δf*_0_, then the sweep rate (Hz/s) is equal to 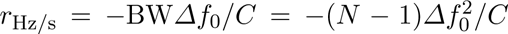, where positive sweep rates are upward. In these experiments, the complex was constructed in the frequency domain by fixing one component at the test frequency (*f*_test_) and placing the remaining components around it to achieve the target bandwidth and approximate the desired sweep rate. With the target bandwidth specified, different sweep rates were obtained by varying the harmonic spacing, *Δf*_0_ (or, equivalently, the number of harmonic components). Because *Δf*_0_ was quantized to be a multiple of 1*/T*, where *T* is the stimulus duration, and *N* must be integer-valued, not all bandwidths and rates are realizable and small adjustments were sometimes necessary. The number of sweep repetitions in the final waveform is given by *N*_sweeps_ = *Δf*_0_*T*. When *N*_sweeps_ was even, we circularly shifted the waveform in time by one half the repetition period (i.e., by an amount *Δt* = 1/2*Δf*_0_) to ensure that one of the repeating sweeps would be centered within the overall stimulus waveform. (When *N*_sweeps_ is odd, this is achieved automatically.)

In all experiments, the Schroeder-phase complexes had a duration of *T* = 480 ms, including 10 ms Blackman-tapered rise/fall times. The target bandwidth spanned frequency components in the range (0.4–1.6)*×f*_test_. To provide sweep rates in more physiologically interpretable units, we convert values in Hz/s to the equivalent exponential rate (oct/s) at the relevant test frequency. At frequencies near *f*_test_ the equivalent local exponential sweep rate (oct/s) is given in terms of the linear rate by *r*_oct_*_/_*_s_ = *r*_Hz_*_/_*_s_/(*f*_test_ ln 2). In these units, sweep rates ranged from approximately 3.6 to 386 oct/s at *f*_test_ ∼ 1 kHz and from approximately 10.8 to 536 oct/s at ∼ 4 kHz. Example stimulus waveforms are illustrated in Fig. 1.

**Figure 1:**
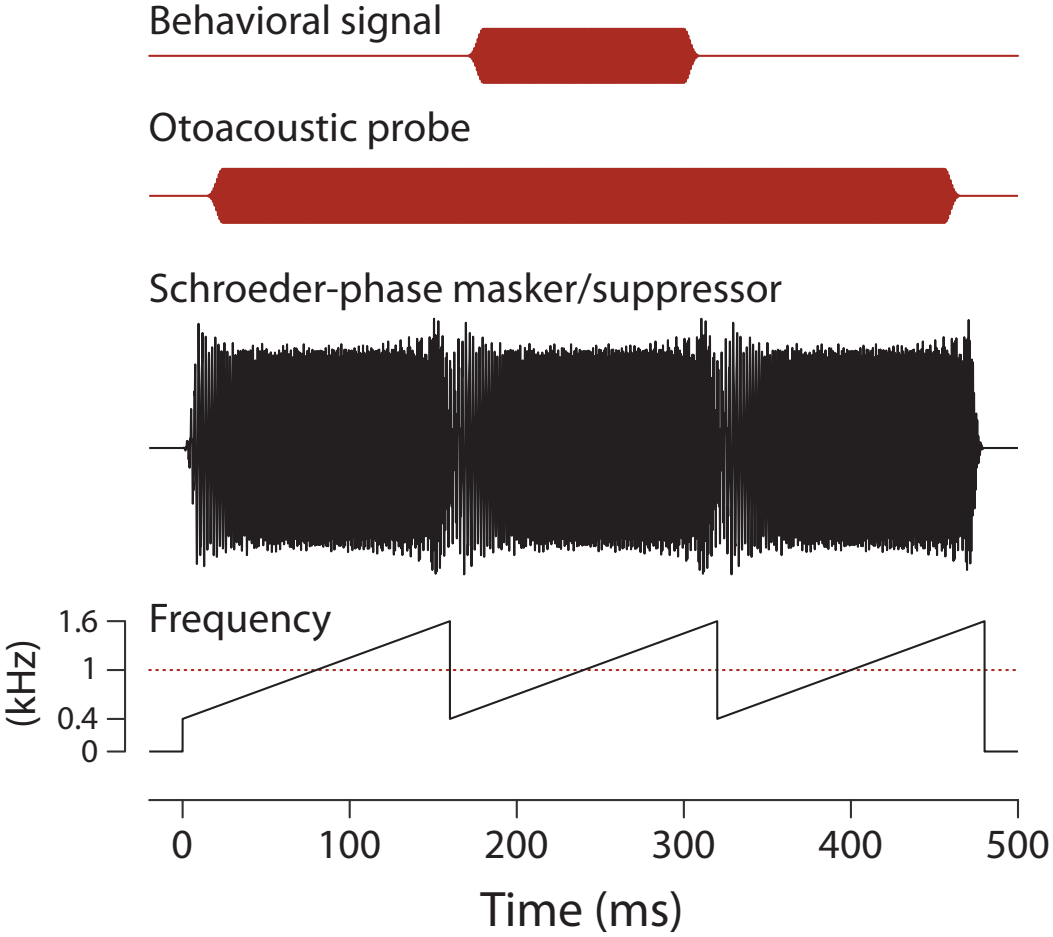
Stimuli used in the behavioral and otoacoustic experiments. The four panels show examples of the behavioral signal, the otoacoustic probe, the Schroeder-phase masker/suppressor, and the (idealized) instantaneous frequency of the sweep waveform. The horizontal dotted line indicates the value of the test frequency (*f*_test_ = 1 kHz). Although the resolution of the figure makes it difficult to discern in the waveform, the Schroeder-phase complex (*Δf*_0_ = 6.25 Hz, corresponding to *N*_sweeps_ = 3 for *T* = 480 ms) repeatedly sweeps upward from 0.4–1.6 kHz at a rate of *r*_Hz_*_/_*_s_ = 7.5 kHz/s. Near 1 kHz, the linear sweep rate *r*_Hz_*_/_*_s_ corresponds to *r*_oct_*_/_*_s_ = 10.8 oct/s. In each case, the waveforms have been padded fore and aft by 20 ms of silence.

### C. Behavioral experiments

The behavioral experiments were designed to determine the effects of sweep rate and direction when using Schroeder-phase complexes to mask a tonal signal of fixed level. The signals were test-frequency tones with a duration of 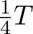 (120 ms), including 10-ms rise/fall times tapered using Blackman windows. The signal was temporally centered within the masker. To minimize possible phase-related variability, the signal phase was matched to that of the masker component at *f*_test_. In all behavioral tasks [i.e., quiet threshold of the signal (signal alone) and masked threshold (signal + masker)], the stimuli were presented in the presence of low intensity notched noise (RMS level 20 dB above the quiet threshold of the signal). The notched noise was included to reduce possible off-frequency listening and help confine detection to the auditory filter centered near *f*_test_. Like the masker, the notched noise had a duration of 480 ms, including a 10-ms Blackman-tapered rise/fall. The noise spectrum spanned approximately 10 Hz to 20 kHz, with a spectral notch in the range (0.4–1.6)*×f*_test_.

Behavioral testing was conducted with the AFC psychoacoustic software package (Ewert, 2013). The stimuli were generated digitally using custom MATLAB (MathWorks, Natick, MA) software, converted to analog using a BabyFace Pro audio interface (RME Audio, Germany), and delivered to Sennheiser HD 280 Pro headphones. A three-interval, alternative forced-choice adaptive tracking procedure was used to estimate the 70.7% correct point on the psychometric function (Levitt, 1971). The three intervals, each visually cued on a computer screen, were separated by silent gaps (500 ms). Subjects used a computer mouse to select the interval containing the signal, with visual feedback provided after each response. For the quiet threshold task, two consecutive correct responses decreased the signal level, while an incorrect response increased it (two-down, one-up). For the masking threshold task, two consecutive correct responses increased the masker level, while an incorrect response decreased it (two-up, one-down).

For each task, step sizes were 8 dB for the first reversal, 4 dB for the second reversal, and 2 dB thereafter. Thresholds were calculated as the mean of the final eight reversals; their standard deviation quantified the variability. Each listening condition was assessed at least twice. A individual run was considered reliable if its standard deviation was less than 5 dB; the run was automatically repeated if the value exceed this amount. Taken together, two reliable runs were deemed acceptable if their thresholds differed by less than 4 dB; if necessary, additional runs were collected to meet this criterion. The final thresholds for each listening condition were calculated as the mean of the last eight reversals from each of the two final runs (16 reversals total) with a standard deviation calculated across those reversals. These values constitute the data reported in the current study.

Prior to official data collection, subjects received 45–60 min of training as needed to familiarize themselves with the required tasks (listening for a tonal signal in quiet and masked conditions) and the attention needed to complete them reliably. Following successful training, subjects first completed the quiet signal threshold task. In subsequent masking tasks, the signal was fixed at a sensation level (SL) 20 dB above threshold, and the masker level adaptively adjusted to determine the lowest level needed to mask the signal. The signal level was chosen to ensure clear audibility while remaining in the relatively low-level “linear” regime used for the otoacoustic measurements (corresponding sound levels averaged approximately 30 and 40 dB SPL near 1 and 4 kHz, respectively). The low signal level also help provide the dynamic range needed to measure masking effectiveness across sweep conditions. Masker sweep rate and direction conditions were presented in randomized order.

### D. Otoacoustic experiments

To obtain a noninvasive measure of the cochlear suppression produced by the same frequency sweeps used as maskers in the behavioral experiments, we measured the OAEs evoked by test-frequency probes using the interleaved suppression paradigm (Shera and Guinan, 1999) while employing suppressors consisting of Schroeder-phase complexes of varying rates and directions. SFOAE suppression residuals were extracted from ear-canal pressure measurements recorded during an interleaved four-interval stimulus sequence [*p*_1_ = response to probe alone, *p*_2_ = respone to probe with suppressor(+), *p*_3_ = response to probe alone (repeated), and *p*_4_ = response to probe with suppressor(−), where the (±) indicate the polarity of the suppressor]. The suppression residual waveform is defined as *p*_res_ = (*p*_1_ + *p*_3_)/2 − (*p*_2_ + *p*_4_)/2, a formula which (ideally) eliminates the probe and suppressor waveforms from the sum.

With the probe held fixed at the test frequency, different sweep rates and directions were explored in randomized order. For each combination of {frequency, rate, direction*}*, 64 repetitions of the four-interval stimulus sequence were presented. From each of the corresponding residual waveforms (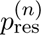, with *n* = 1 … 64), the complex-valued suppression residual^4^ at the test frequency was estimated using a least-squares fitting procedure applied over the entire steady-state time course of the probe (Kalluri and Shera, 2013; Shera, 2024). Likely artifacts, identified as values with magnitudes lying more than 3 scaled median absolute deviations (MADs) from the median, were identified and removed before averaging the remainder to obtain the final complex-valued estimate. Uncertainties were estimated from the distribution obtained by random resampling from these values (500 samples, with replacement). The noise floor and its uncertainty were estimated by applying the same analysis procedures to the “noise waveforms” obtained by subtracting the time-adjacent residuals [i.e., 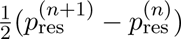].

Sound stimuli were generated and otoacoustic responses recorded using the Etymotic Research ER10X probe system (Elk Grove Village, IL, USA). Signals were sampled at 48 kHz with 24-bit resolution using a RME Babyface Pro audio interface. We used the playrec input-output library (Humphrey, 2008) to control the audio interface using custom software written in MATLAB. In contrast to the behavioral experiments, where the behavioral test signal was 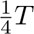 in duration, the tonal probe was here extended to 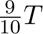 (432 ms; see Fig. 1). The longer probe duration was used to increase the measurement SNR and reduce the total acquisition time. Stimulus levels (40 and 60 dB FPL for the tonal probe and swept suppressor, respectively) were calibrated in-situ to obtain constant forward-pressure level (FPL) across frequency (Scheperle *et al*., 2008, 2011). Probe levels were chosen to facilitate comparison with previous studies of cochlear tuning and delay (e.g., Shera and Guinan, 2003; Shera *et al*., 2002). To reduce movement artifacts during testing, subjects were comfortably reclined and encouraged to watch a subtitled video while remaining as still as possible. To compensate for possible shifts in the probe fit that can occur during the measurement, we repeated the calibration procedures at regular intervals (after every 4 × 64 = 256 presentations of the four-interval stimulus sequence, or roughly every 8–9 min) throughout the measurement session.

## III. Results

### A. Behavioral masking

We measured Schroeder-phase behavioral masking curves as a function of local sweep rate (oct/s) and direction (up and down) at each of two nominal test frequencies (1 and 4 kHz). Sweep rates were chosen to straddle the cochlear dispersion rate, *d̂*, as estimated from Eq. (1) evaluated at *f*_test_. Figure 2 gives the results and estimates of their uncertainties for two representative subjects obtained at a nominal test frequency of 1 kHz. At each combination of rate and direction, masking levels (top panel) are defined as the minimum sweep level needed to prevent reliable detection of the test-frequency tone, whose level is fixed throughout. The differences between the masking curves measured in the two sweep directions (down minus up) are shown in the bottom panel.

**Figure 2:**
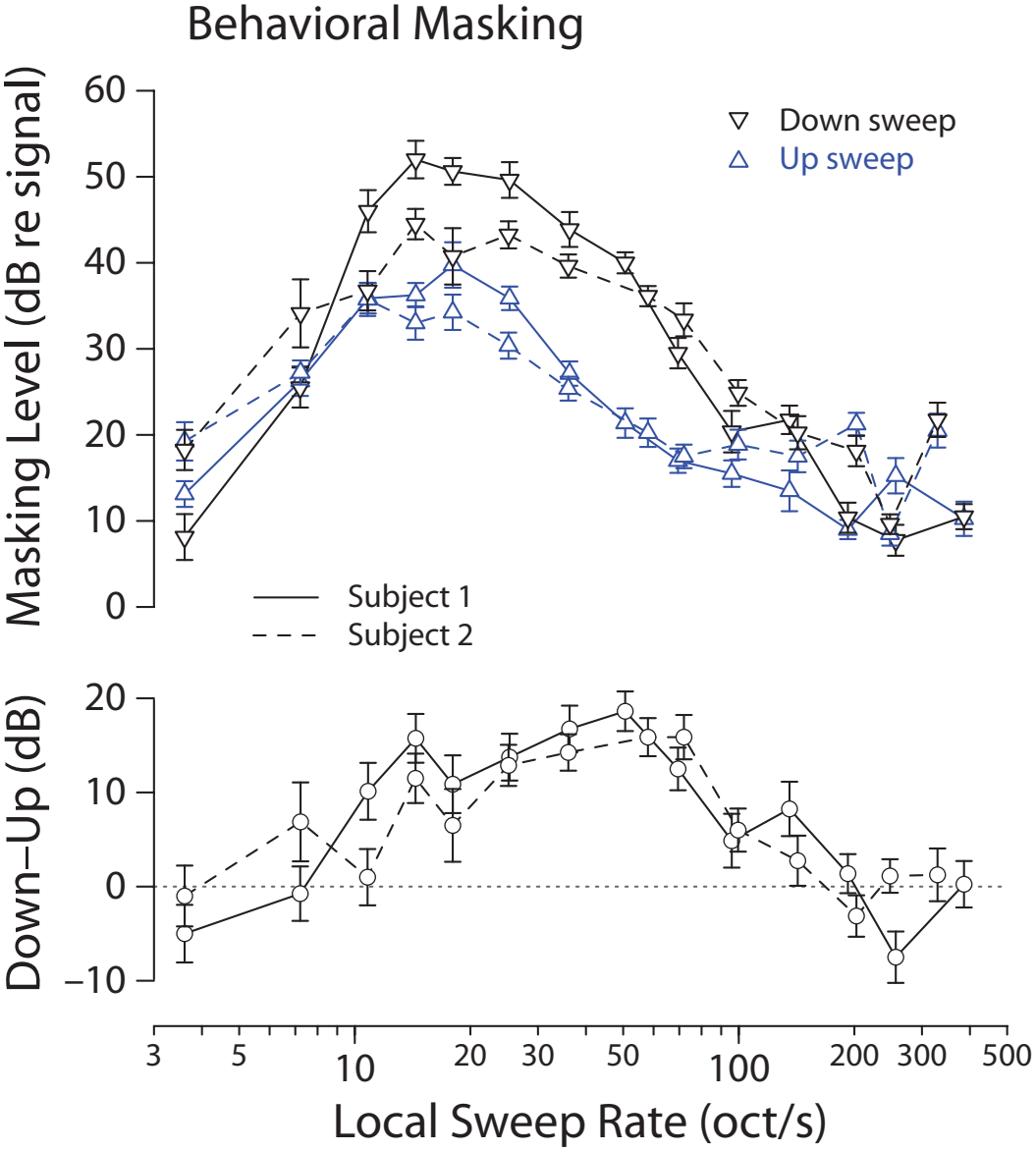
Behavioral masking curves and directional rate tuning in two example subjects. The plots give Schroeder-phase masking levels (top panel) and masking-level differences (downsweep minus upsweep; bottom panel) vs the equivalent local exponential sweep rate (oct/s). Results for both upsweeps (blue *△*) and downsweeps (black ▽) are shown at the nominal test frequency of 1 kHz. Subjects #1 and #2 are shown using solid and dashed lines, respectively. The actual test frequencies (*f*_test_ = {1.14, 0.94*}* kHz in subjects {#1, #2*}*, respectively) were determined by the locations of nearby maxima in each subject’s SFOAE spectrum. In all plots, the error bars give estimates of the measurement uncertainty (standard errors of the mean, SEMs).

Although the data here span a much wider range of sweep rates than are typically employed (see Supplementary Information, Fig. S1), the results are broadly consistent with those of previous behavioral studies (e.g., Smith *et al*., 1986; Kohlrausch and Sander, 1995; Oxenham and Dau, 2001b). Positive masking-level differences imply that upsweeps make more effective maskers (i.e., they mask the test tone at lower sweep levels) than downsweeps. As expected, directional masking differences are small at both the slowest and the fastest rates. At intermediate rates, differences in masking efficacy reach almost 20 dB, peaking at sweep rates in the range 50–70 oct/s in these two subjects.

### B. Otoacoustic suppression

To assess the relative strength of cochlear mechanical suppression produced by the maskers used in the behavioral experiments, we measured the OAEs evoked by test-frequency probes while employing the same Schroeder-phase complexes as suppressors. Figure 3 gives the SFOAE suppression residuals and estimates of their uncertainties for the same two subjects whose masking data are shown in Fig. 2 (*f*_test_ ∼ 1 kHz). Suppression residuals are defined as the difference between the

**Figure 3:**
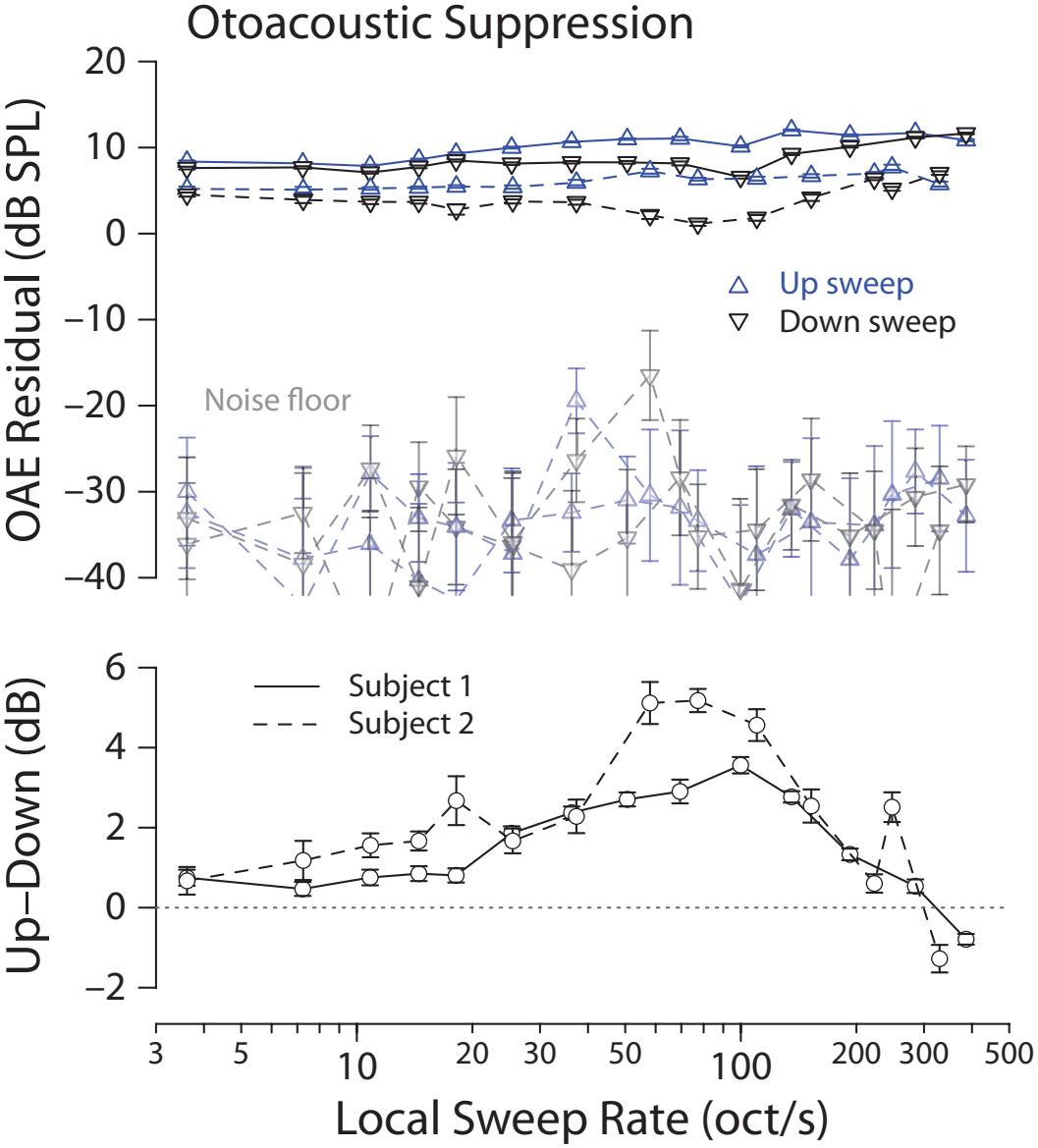
Otoacoustic suppression residuals and directional rate tuning for the same two subjects whose behavioral results are shown in Fig. 2. The plots give suppression residual levels (top panel) and their differences (upsweep minus downsweep; bottom panel) vs the equivalent local sweep rate (oct/s). Results for upsweeps (blue *△*) and downsweeps (black ▽) are shown at the identical test frequencies employed in the behavioral experiments (nominally 1 kHz). In the top panel, estimates of the corresponding OAE measurement noise floors are shown using semi-transparent symbols. As in Fig. 2, data from subjects #1 and #2 are shown using solid and dashed lines, respectively, and error bars give estimates of the measurement uncertainties (SEMs).

OAE evoked by the probe alone and the OAE evoked by the probe in the presence of the suppressor. Thus, larger residuals indicate stronger suppression; indeed, all residuals would vanish if the system were linear. Unlike the behavioral masking levels, which are real numbers, the otoacoustic suppression residuals are complex-valued and have both a magnitude and a phase. We found no consistent or systematic rate- or direction-dependent patterns in the residual phase and so focus here solely on the magnitude.

Our working hypothesis posits that cochlear dispersion causes upsweeps to produce stronger suppression (and hence larger residuals) than downsweeps. We expect upsweeps to yield stronger overall suppression because dispersion acts to prolong the temporal envelope of the sweep-response at the test-tone place (Charaziak, 2026), increasing its effect on the probe and the resulting evoked emission. The suppression residuals shown in the top panel (Fig. 3) are consistent with this view: at the intermediate sweep rates where directional effects are seen, upsweeps produce larger residuals than downsweeps. These differences are quantified in the bottom panel, which shows residual level differences (up minus down). The sign of the difference (up−down) is the opposite of that used in the behavioral experiments (down−up) because the metric of potency is reversed: in the behavioral experiments, more effective maskers require *lower* masking levels; in the otoacoustic experiments, more effective suppressors produce *greater* residuals. Compared to the directional masking differences, the suppression differences lie along a similar bell-shaped curve (cf. Fig. 2) but have smaller maxima (about 4–5 dB in these two subjects) and appear to peak at slightly higher sweep rates (80–100 oct/s). In both cases, however, the largest differences occur at sweep rates consistent with the range expected based on traveling-wave dispersion (*d̂* ∼ 35–105 oct/s).

### C. Rate dependence of directional tuning in masking and suppression

Pooling the data across the available subjects (Fig. 4) reinforces the trends evident in the two examples (Figs. 2 and 3). The four panels in the figure show rate tuning (directional difference curves) for both masking and suppression at the two test frequencies chosen to probe mid- and and high-frequency regions of the cochlea (1 and 4 kHz). The patterns are robust: Aside from a small handful of outlying cases—whose unusually large uncertainties suggest that those subjects had some difficulty performing the behavioral detection task and/or sitting quietly for the OAE measurements—the data appear reassuringly consistent across subjects.

**Figure 4:**
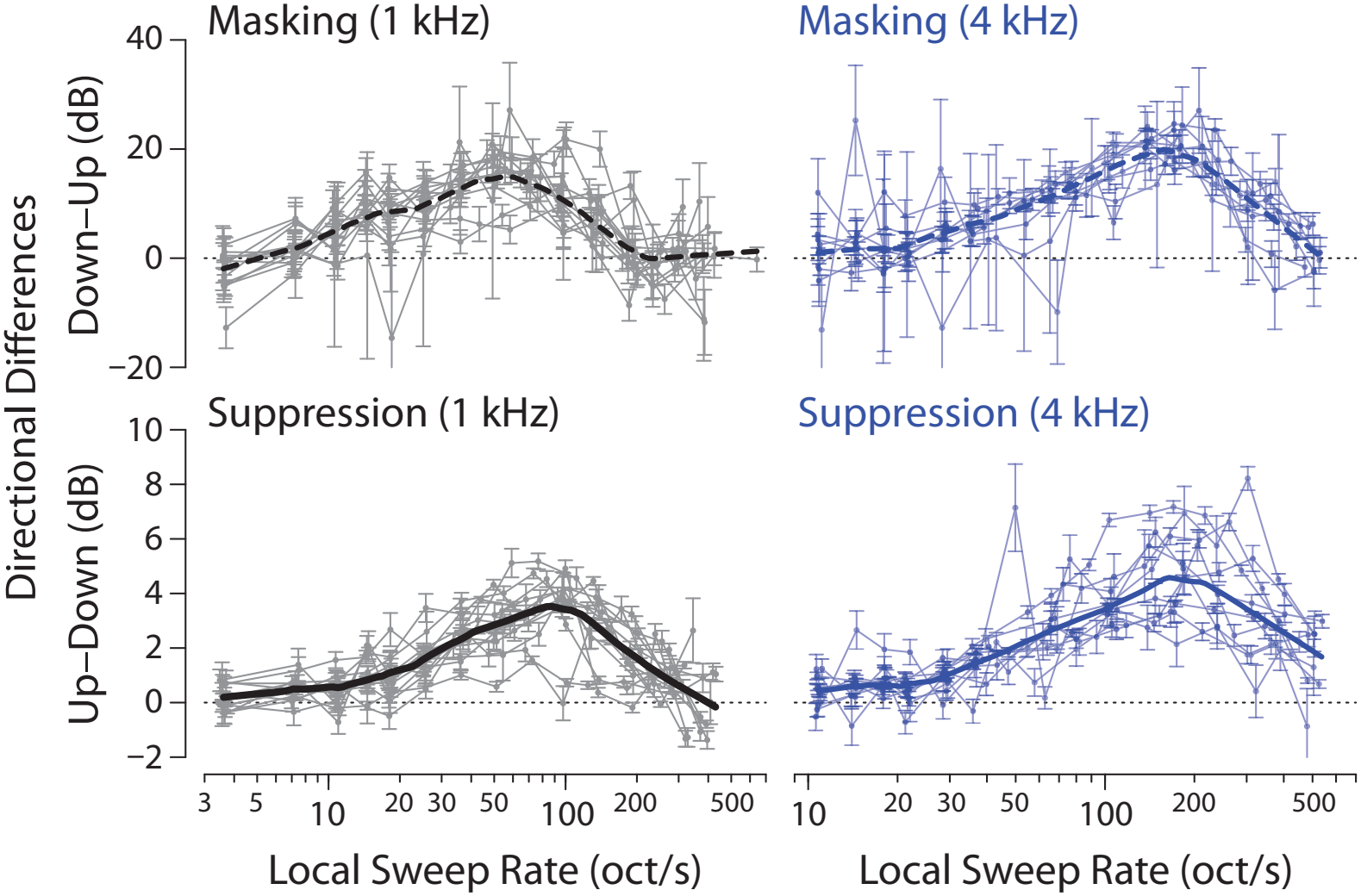
Rate tuning of directional differences and their trends at two nominal test frequencies. The plots show individual difference curves for both behavioral masking (top row) and otoacoustic suppression (bottom row) for all available subjects (thin lines). The measurements and their uncertainties are plotted versus local sweep rate at nominal test frequencies of both 1 and 4 kHz (grey and blue lines in the left and right columns, respectively). Loess trend lines (Cleveland, 1993) are superposed to guide the eye (thick dashed and solid lines for masking and suppression, respectively). The number of subjects contributing to each plot is given along the diagonal in Table I.

Relationships among the various tuning curves are easier to appreciate if the loess trend lines are extracted and plotted together on the same axes (Fig. 5). Although the masking and suppression curves have generally similar bell-shaped profiles, they clearly differ in the overall size of the effect: the behavioral curve has a peak some 10–15 dB higher than its otoacoustic counterpart. In most other respects, however, the curves behave similarly. In both cases, the curves at 4 kHz have larger amplitudes and peak at higher sweeps rates than those at 1 kHz. All rate tuning curves also have similar widths.

**Figure 5:**
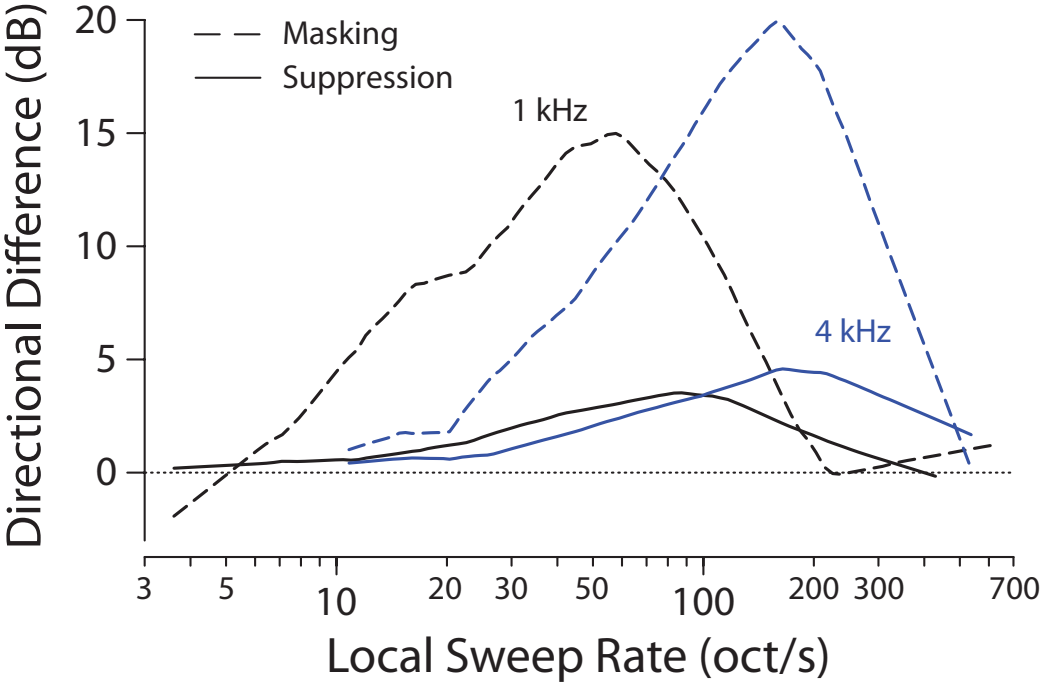
Directional difference trends replotted from Fig. 4 all on the same axes. Masking trends are shown with dashed lines; suppression trends with solid lines. Trends at nominal test frequencies of 1 and 4 kHz are shown in black and blue, respectively.

#### 1. Quantifying the directional tuning

To quantify these impressions we fit Gaussians to the individual difference curves in every subject (see in Figs. 2 and 3). All fitting was done using weighted least squares and with reference to the same axes on which the data are displayed (i.e., amplitude in dB and after transforming the local sweep rate to a logarithmic coordinate). The Gaussian model generally provided excellent fits, yielding a median *R*^2^ value of 0.78 (range = [0.48, 0.97]) and showing no significant dependence on either test frequency (1 or 4 kHz) or the type of measurement (masking or suppression). The fitting procedure yields estimates and uncertainties of the height of the peak (*Â*_dc_), its location along the rate axis (*r̂*_dc_), and the width of the curve. (The subscript “dc” stands for “difference curve”.) To provide an intuitive, dimensionless measure of the relative sharpness of rate tuning, we express the width estimate as an equivalent *Q*-value, defined as the ratio of peak location (or “characteristic rate”) to full width at half maximum (*Q*_dc_ = *r̂*_dc_/FWHM). Table II summarizes the results.

**Table II:**
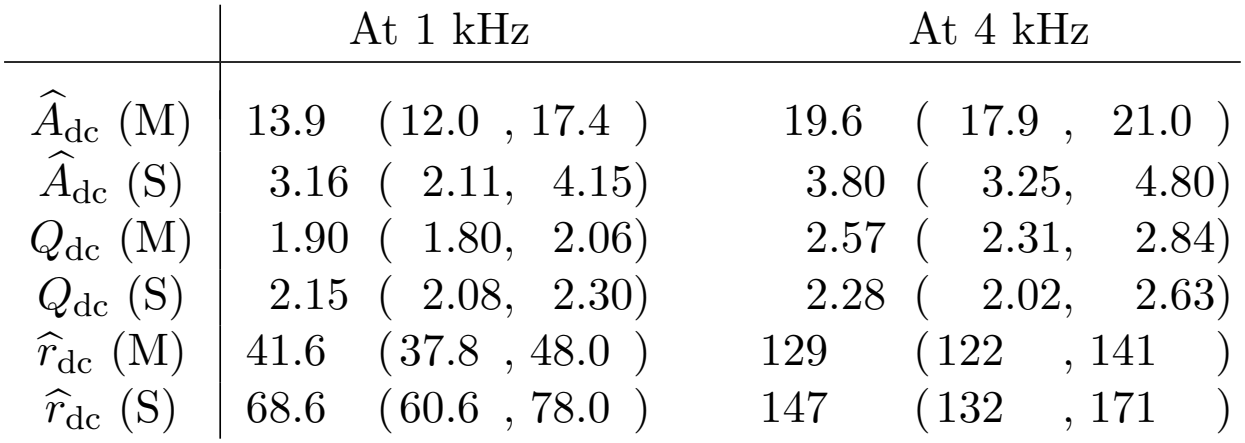
Gaussian parameter values (*Â*_dc_, *Q*_dc_, *r̂*_dc_) and their 95% confidence intervals (CIs, in parentheses). The values are the weighted means computed from parameter estimates obtained by fitting the individual difference curves (see Fig. 4). Confidence intervals were estimated by resampling with replacement. The left and right columns give values corresponding to nominal test frequencies of 1 and 4 kHz, respectively; The letters “M” and “S” identify results from the behavioral masking and otoacoustic suppression experiments. The tabulated values and their error bars appear as red dots in Fig. 6 and 7. Non-overlapping CIs indicate potentially meaningful pair-wise differences at a statistical significance level of 5%. Note that all numbers are aligned on the (sometimes virtual) decimal point.

|  | At 1 kHz | At 4 kHz |
|---|---|---|
| *Â*<sub>dc</sub> (M) | 13.9 (12.0, 17.4) | 19.6 (17.9, 21.0) |
| *Â*<sub>dc</sub> (S) | 3.16 (2.11, 4.15) | 3.80 (3.25, 4.80) |
| *Q*<sub>dc</sub> (M) | 1.90 (1.80, 2.06) | 2.57 (2.31, 2.84) |
| *Q*<sub>dc</sub> (S) | 2.15 (2.08, 2.30) | 2.28 (2.02, 2.63) |
| *r̂*<sub>dc</sub> (M) | 41.6 (37.8, 48.0) | 129 (122, 141) |
| *r̂*<sub>dc</sub> (S) | 68.6 (60.6, 78.0) | 147 (132, 171) |

Although rendered somewhat problematic by the relatively small number of subjects in each group, statistical tests both corroborate the obvious trends and hint at subtler structure in the data. As anticipated from the loess curves (Fig. 5), the peak heights *Â*_dc_ for masking and suppression differ dramatically at both 1 and 4 kHz (Fig. 6, top). Although linear mixed-effects modeling (see Supplementary Information) finds no significant dependence on frequency, the 95% confidence intervals reported in Table II do not quite overlap for the behavioral experiments. In contrast to the peak heights, the quality factors *Q*_dc_ are generally similar between measurement types but differ somewhat across frequency (Fig. 6, bottom). Indeed, for both masking and suppression, mean *Q*_dc_ values are somewhat larger at the higher frequency, but the effect is only significant for the masking.

**Figure 6:**
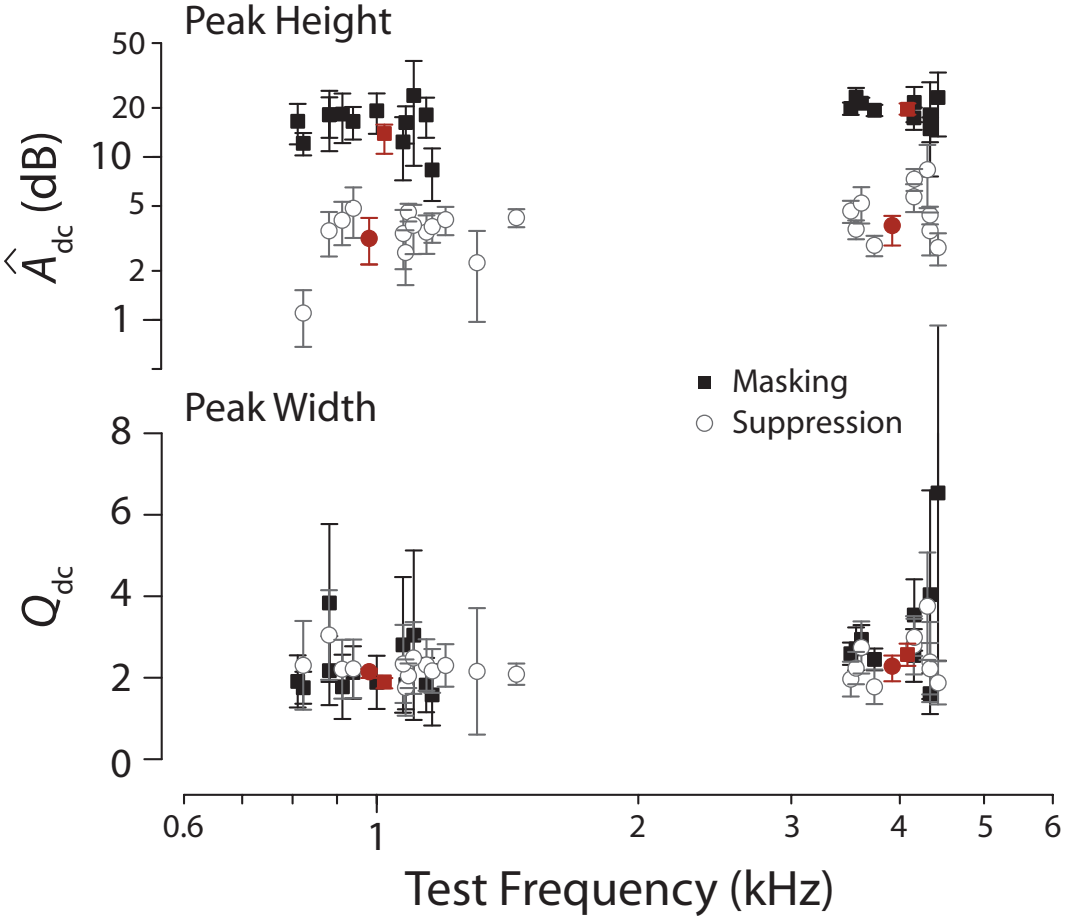
Estimates of peak height and tuning sharpness for the directional difference curves. The estimates of peak height *Â*_dc_ (top panel) and quality factor *Q*_dc_ (bottom panel) were obtained from Gaussian fits to the curves shown in Fig. 4 and are plotted as a function of test frequency. Masking estimates are shown using solid squares (▪) and suppression estimates using open circles (*◦*). Error bars span the 95% confidence intervals. For each group, the red symbols and error bars give the weighted means and their 95% confidence bounds, as estimated by randomized resampling with replacement.

In the present context, the most mechanistically interpretable parameter is the “characteristic rate”—the sweep rate at the peak of the directional difference curve (see Fig. 7). If, as hypothesized, cochlear traveling-wave dispersion plays an essential role in creating the directional differences, then the frequency dependence of the characteristic rate, *r̂*_dc_, should follow the dispersion rate. The solid line in Fig. 7 shows the frequency dependence of the dispersion estimate *d̂*(CF), as computed using Eq. (1) in conjunction with published values of human SFOAE delay (Shera and Guinan, 2003) and averaged tuning ratios for cat, guinea pig, and chinchilla (Joris *et al*., 2011; Shera *et al*., 2010). At 1 kHz, our back-of-the-envelope estimate of the dispersion rate yielded *d̂* ∼ 35–105 oct/s, a range whose central value is in good agreement with the mean otoacoustic value reported in Table II (*r̂*_dc_ = 68.6).

**Figure 7:**
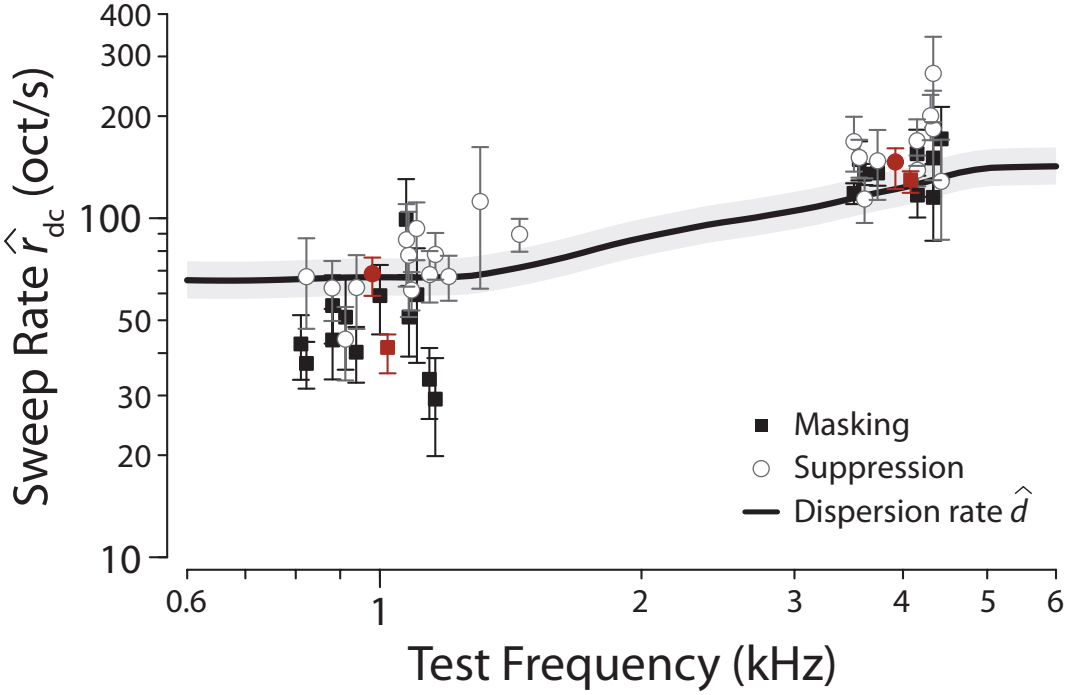
Estimates of characteristic rate (sweep rate at the peak for the directional difference tuning curves) versus test frequency. The estimates of *r̂*_dc_ were obtained from Gaussian fits to the curves shown in Fig. 4. As in Fig. 6, masking estimates are shown using solid squares (▪) and suppression estimates using open circles (*◦*). Error bars span the 95% confidence intervals. For each group, the red symbols and error bars give the weighted means and their 95% confidence bounds, as estimated by resampling with replacement. The solid curve shows the estimated dispersion rate *d̂*, computed using Eq. (1). The constant *c*_0_ was adjusted to match the mean OAE suppression results at 1 kHz. The gray region straddling the curve represents the uncertainty band derived from the 95% confidence intervals for *r̂*_dc_.

To obtain the dispersion curve shown in Fig. 7, the constant *c*_0_ was adjusted to match the mean suppression results at 1 kHz (giving *c*_0_ *≈* 8.5). The flanking uncertainty band reflects only the uncertainty in the resulting value of *c*_0_; uncertainties in other aspects of Eq. (1) for *d̂*(CF) are more difficult to quantify and are not included. Although adjusting *c*_0_ guarantees agreement with the 1 kHz OAE data, note that the dispersion estimate *d̂*(CF) accurately predicts the 4-kHz values of *r̂*_dc_ for both the otoacoustic and behavioral data. The distributions of *r̂*_dc_ values for masking and suppression overlap appreciably at both test frequencies; nevertheless, statistically significant differences between the means occur at 1 kHz (but not at 4). Despite these differences, the measured characteristic rates are in compelling overall agreement with predictions based on the estimated dispersion curve.

### D. Rate trends for masking and suppression

Our focus thus far has been on the tuning of directional differences (Figs. 5–7), derived dimensionless functions whose form is ostensibly easier to interpret—at every rate, the two maskers differ only in sweep direction and so many complications presumably divide out. Nevertheless, the raw behavioral and otoacoustic response curves themselves provide additional evidence supporting a connection between masking and dispersion. Once again, the data are notably consistent across listeners (see the examples shown in the top panels of Figs. 2 and 3), and we therefore focus on the trends obtained by loess fitting to the pooled data (Fig. 8).^5^ The masking and suppression curves have obvious differences, including a substantial disparity in overall scale—whereas the suppression curves vary with sweep rate by roughly 6 dB, the masking curves vary by almost 40 dB. In addition, because the relevant metrics have reversed polarity, the relative positions of upsweeps and downsweeps are interchanged. In the top panel, stronger maskers require *lower* sound levels; in the bottom panel, stronger suppressors yield *larger* OAE residuals. Another clear difference occurs at the slowest sweep rates (i.e., ≲ 15 oct/s). At rates well below the characteristic rate *r̂*_dc_ (see triangles on the plots), suppression varies little but behavioral masking levels increase rapidly. Evidently, as sweeps of either direction become less tonal and gather speed towards *r̂*_dc_, their effectiveness as maskers decreases.

**Figure 8:**
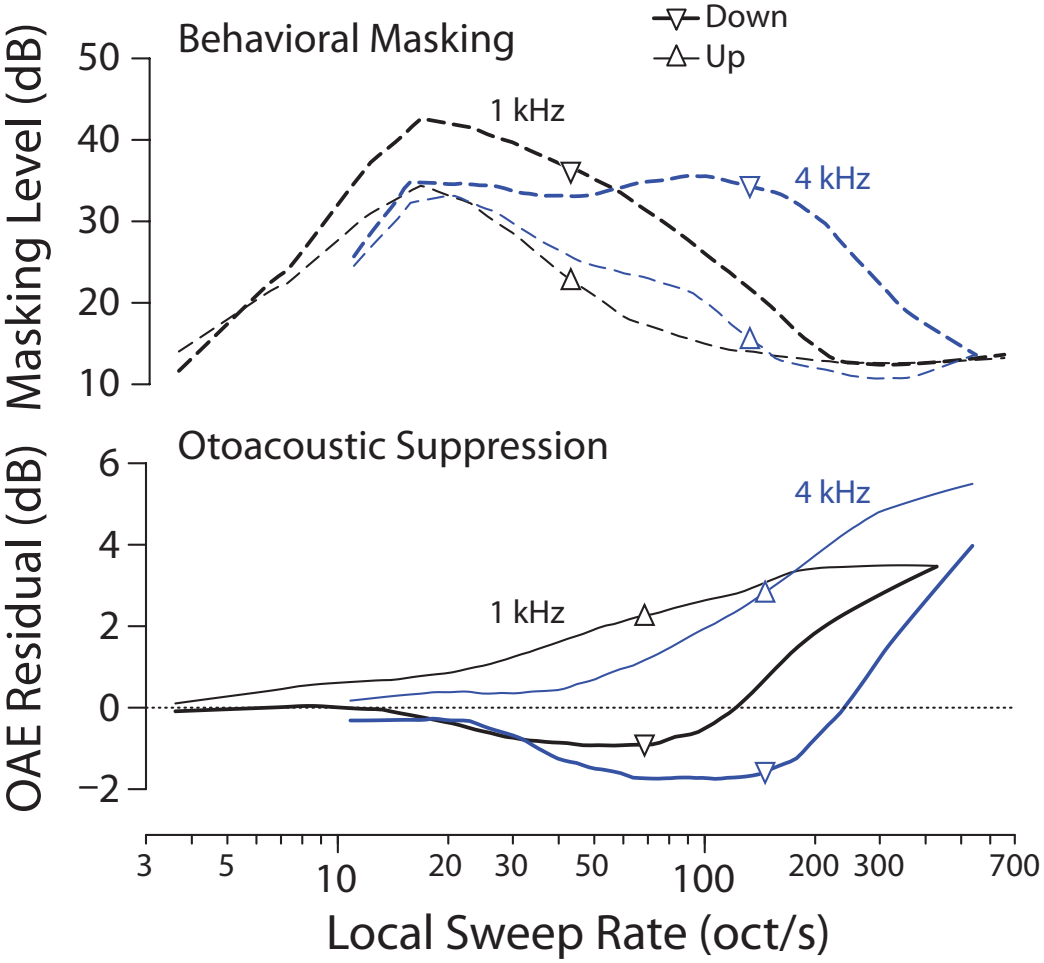
Rate trends for behavioral masking and otoacoustic suppression. The top panel shows behavioral masking levels and the bottom panel SFOAE suppression residual levels versus equivalent local sweep rate (oct/s). The curves were obtained by fitting loess trend lines to the pooled data from all subjects. (Example curves from two individual subjects are shown in the top panels of Figs. 2 and 3.) The trends for upsweeps (thin lines) and downsweeps (thick lines) are labeled with up- (*△*) and downward (▽) pointing triangles, respectively. The triangles also mark the corresponding mean values of *r̂*_dc_ from Table II. Trends at the nominal test frequency of 1 kHz are shown in black; trends at 4 kHz in blue. For clarity, the frequency dependence of mean OAE level was removed by shifting the 1 and 4 kHz residual levels so that they both approach 0 dB (dotted horizontal line) at the slowest sweep rates; the relative positions of the up- and downsweep curves at each frequency are not affected by this shift.

Notwithstanding these basic differences, the masking and suppression curves also have strong qualitative similarities that are easily appreciated visually by replotting the data in a special way. Figure 9 shows the data as a function of the inverse normalized rate, *r̂*_dc_*/r*_oct_*_/_*_s_, where, for each curve, the appropriate values of *r̂*_dc_ were taken from Table II. When plotted in this way—while using separate left and right ordinates that reduce the salience of the difference in overall scale—the features at the two test frequencies come into remarkable alignment and the masking and suppression curves appear as approximate mirror images of one another other. On the interval −1 *≤ r̂*_dc_*/r*_oct_*_/_*_s_ ≤ 1, for example, the masking curves reach a local minimum and the suppression curves a local maximum. (The mirroring results from the polarity reversal.) Thus, the overall strengths of masking and suppression grow monotonically at high rates (*|r*_oct_*_/_*_s_*| >* r̂_dc_), where faster sweeps produce both greater masking and greater suppression.

**Figure 9:**
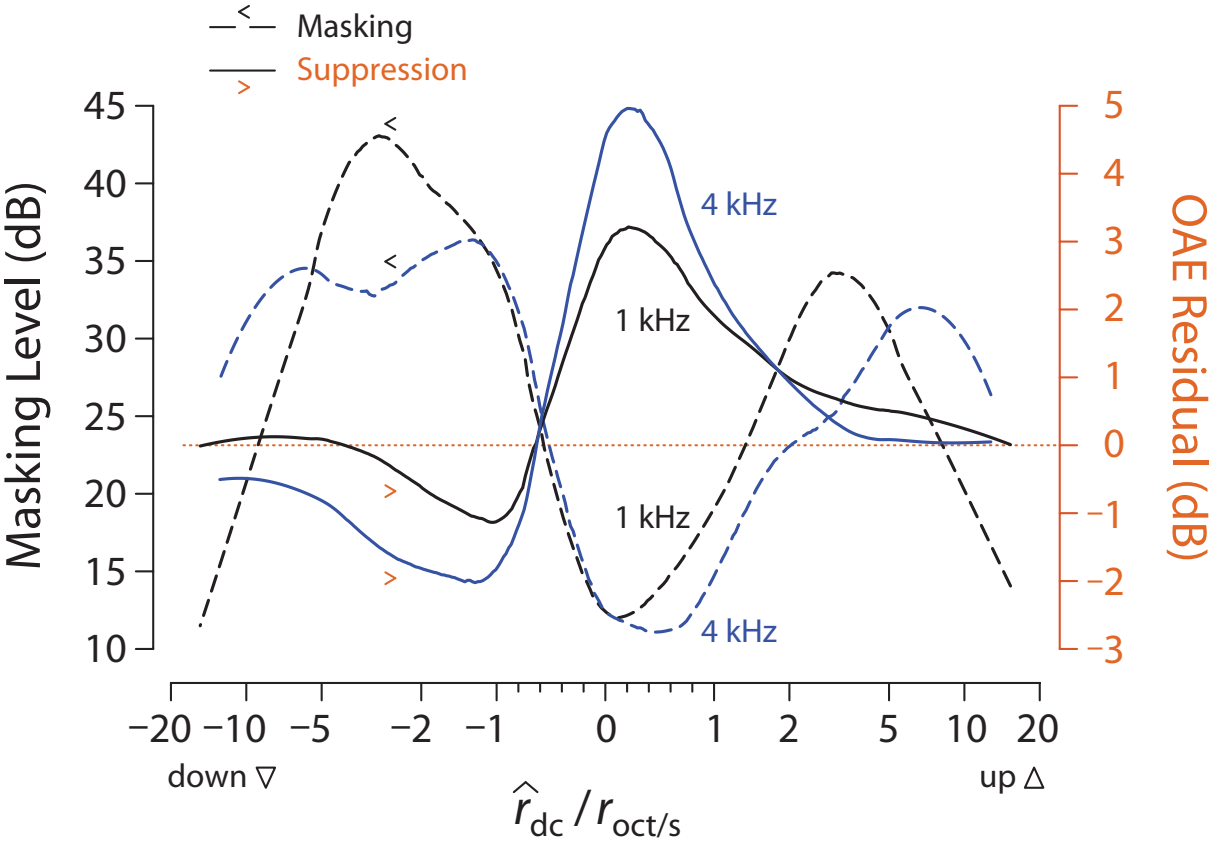
Trends for behavioral masking and otoacoustic suppression plotted as a function of inverse normalized sweep rate, *r̂*_dc_*/r*_oct_*_/_*_s_. Masking levels are shown with dashed lines and referenced to left ordinate; residual levels are shown with solid lines and reference to the right (orange). The left (*<*) and right (*>*) arrowheads adjacent to each curve point to the relevant axis. As in Fig. 8, the curves were obtained by fitting loess trend lines to the pooled data from all subjects. Trends at the nominal test frequency of 1 kHz are shown in black; trends at 4 kHz in blue. The abscissa is linear for *|r̂*_dc_*/r*_oct_*_/_*_s_*| <* 1 and logarithmic elsewhere. For each curve, the corresponding values of *r̂*_dc_ were taken from Table II. As in Fig. 8, the frequency dependence of mean OAE level was removed by shifting the 1 and 4 kHz residual levels so that they both approach 0 dB (dotted orange line) at the slowest sweep rates.

The inverse normalized rate *r̂*_dc_*/r*_oct_*_/_*_s_ used along the abscissa in Fig. 9 can be thought of as representing an “effective” Schroeder curvature *C*. In our experiments, we achieved different sweep rates,

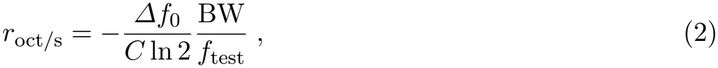

by varying the harmonic spacing (*Δf*_0_) and hence the number of components in the tone complex (see Sec. II.B); the fractional bandwidth (BW*/f*_test_) was held constant and the magnitude of the curvature parameter was fixed at unity (*|C|* = 1). Equation (2) implies, however, that identical sweep rates could have been achieved (at least formally) by fixing *Δf*_0_ and varying *C*. If we had fixed *Δf*_0_ at a spacing determined by the characteristic rate (r̂_dc_), the “effective” *C* value for our measurements would be *C*_effective_ ≐ −*r̂*_dc_/*r*_oct/s_ (i.e., simply the negative of the abscissa used in Fig. 9). Plotting the data in this way provides a representation analogous to that adopted by Oxenham and Dau (2001b), who measured signal thresholds (rather than masking levels) for various harmonic spacings *Δf*_0_ as a function of *C* (with *|C| ≤* 1). Although the sweep rates obtained via the two methods—either varying *Δf*_0_ or varying *C*—are formally equivalent, the same is not necessarily true of the behavioral or otoacoustic responses. For example, fixing *Δf*_0_ and varying *C* produces anomalous results for *|C| >* 1 (cf. Lentz and Leek, 2001). Since *|C|* can be interpreted as the stimulus “duty cycle”, duty cycles greater than 1 produce stimulus “wraparound” effects and are inherently problematic.

Given the many potential factors involved, understanding either the detailed shapes of the curves obtained in Fig. 9 or their relationships with one another remains challenging. Nevertheless, our results suggest that the enterprise is perhaps easier than it might have been: The qualitative family resemblances between masking and suppression revealed here presumably arise through common underlying mechanisms.

## IV. Discussion

Despite the ecological importance of frequency-modulated (FM) sounds for communication across species, the auditory mechanisms that support FM processing and perception remain incompletely understood. We combined psychophysical and physiological measurements performed using up- and downward directed frequency sweeps to assess the contribution of traveling-wave dispersion to shaping the directional dependence of human behavioral masking. We hypothesized that if behavioral masking and otoacoustic suppression share a common underlying mechanism grounded in cochlear dispersion, then the two experimental paradigms should demonstrate similar dependencies on sweep rate and direction. Furthermore, the form of this common tuning should be determined, in some way, by the dispersion rate, whose value can be estimated using OAE delays.

### A. Behavioral masking vs otoacoustic suppression

Our experiments reveal both compelling similarities and (not surprisingly) important differences between the behavioral and otoacoustic results. In both paradigms, and at both test frequencies employed, upward sweeps are more effective as maskers or suppressors than downward sweeps. Both yield directional difference tuning curves with a nonmonotonic, bell-shaped dependence on sweep rate (see Fig. 4). These curves have a similar sharpness of tuning (quality factors, *Q*_dc_) and peak at similar characteristic sweep rates. Note, however, that although the distributions of *r̂*_dc_ overlap at both test frequencies, near 1 kHz the behavioral difference curves peak at mean characteristic rates averaging some 40% lower than for the otoacoustic suppression curves. (At 1 kHz, most subjects (75%) participated in both experiments; excluding the others does not change this conclusion.) Near 4 kHz the tuning characteristics are statistically indistinguishable. Finally, the characteristic rates and their frequency dependence are generally well predicted by estimates of the cochlear dispersion rate, *d̂*(CF), obtained from independent OAE measurements.

The most obvious contrast between the results of the behavioral and otoacoustic paradigms involves the magnitudes of their respective effects, as quantified by the values of *Â*_dc_. Although the rate tuning of upward-downward masking differences appears consistent with an origin in cochlear dispersion, the masking differences themselves are much larger than can be accounted for by the observed directional differences in OAE suppression. Unfortunately, the nature of the two metrics complicates the comparison between the behavioral and otoacoustic results: Whereas the behavioral experiments are iso-output (the signal is fixed but the masker level is adjusted to produce a criterion behavioral response), the otoacoustic experiments are iso-input (probe and suppressor levels are both fixed). In nonlinear systems, the difference can be significant. Small changes in input, for example, can produce disproportionately large changes in output (e.g., Lopez-Poveda and Eustaquio-Martin, 2013). Although mechanical suppression presumably contributes to the observed masking differences (e.g., Delgutte, 1990; Charaziak, 2026), neural processes clearly boost the magnitude of the directional effect as it percolates upward through the auditory system and becomes manifest in behavioral responses.

Although the mechanisms and pathways that shape the directional dependence of behavioral masking remain to be fully clarified, the data presented here may provide valuable clues, if only those clues can be properly decoded. For example, our finding that differences in characteristic rate *r̂*_dc_ between masking and suppression are significant at 1 kHz but not at 4 suggests that at low frequencies mechanisms other than dispersion (and/or suppression) contribute to the rate tuning of the behavioral response. In this respect, the observed frequency dependence appears consistent with the notion that suppression is less important for masking at low frequencies (e.g., Gifford and Bacon, 2022). It may also be significant that 1 and 4 kHz fall conspicuously on opposite sides of the neural phase-locking divide. Note, however, that if other mechanisms indeed contribute to determining the value of *r̂*_dc_, they evidently do so in a way that leaves other characteristics of the response relatively unaffected. After normalizing out differences in characteristic rate, not only do the directional difference curves for both masking and suppression appear qualitatively similar (Fig. 4), but so, too, do the the raw masking and suppression curves themselves (Fig. 9).

Given the host of neural and other processes involved in transforming organ-of-Corti motion into auditory perception, we are surprised that the tuning of the behavioral and otoacoustic difference curves—not to mention the shapes of the masking and suppression curves (Fig. 9)—are as similar as they are. These evident similarities—seemingly unlikely a priori—prompt a number of questions about their origins. For example, if rate tuning (e.g., the value of *r̂*_dc_) is established in the periphery by traveling-wave dispersion, is that tuning subsequently inherited dynamically by higher levels of the auditory system? Or is the evident match between the two somehow hard-wired, perhaps shaped by ascending or descending interactions during development (cf. Shera, 2015)? Additional studies are needed to disentangle these possibilities.

A principal motivation for the current study was the expectation that understanding the rate and directional dependence of masking and suppression would help elucidate the cochlear processing of sounds relevant to human communication. As it turns out, our results suggest that the dispersive characteristics of speech and hearing are reasonably well matched. Recall that formant transitions often involve speech frequency components that sweep upward or downward over time (Delattre *et al*., 1955b; Schouten, 1985, 1986; Schouten and Pols, 1989; Stevens, 1998). These frequency modulations constitute an important carrier of linguistic information in the speech signal (Delattre, 1958; Liberman *et al*., 1967). At the lower test frequency important for speech perception (1 kHz), the masking and suppression difference curves appear tuned to sweep rates comparable to those found in these formant transitions (10–50 oct/s).

### B. Dynamic interpretation of the dispersion rate

Our estimate of the disperson rate *d̂*(CF) began by approximating the “glide slope” to find the phase curvature of the cochlear filters (Shera, 2001; Charaziak, 2026). The emphasis on phase curvature adopts a filterbank perspective characteristic of the behavorial masking literature. Behavioral studies that employ Schroeder-phase complexes often view the problem through a lens focused on the frequency domain, emphasizing the number and spacing of the static frequency components within the harmonic complex while sidelining the emergent, more temporal aspects of the stimulus; indeed, equivalent sweep rates are rarely computed or reported. But an alternative viewpoint emphasizing the dynamic nature of swept-tone stimuli is available. Indeed, as remarked earlier, a formula equivalent to Eq. (1) for *d̂*(CF) can be derived by estimating the group velocity of the traveling wave at its peak (Shera, 2024). (Although the group velocity is naturally given in conventional units of speed, such as m/s, it can be reexpressed as the equivalent number of octaves per second using the tonotopic map.) In this view, slow sweeps and fast sweeps are distinguished by comparison with the speed of the traveling wave. If a sweep stimulus traverses some relevant region of the cochlea much more slowly than the traveling wave, then the cochlear response approximates the steady state, and the sweep can therefore be regarded as “slow.” At the other extreme, when the sweep moves along the sensory tissue much more rapidly than the traveling wave, then the cochlear response is transient in nature, and the sweep is therefore “fast.”

The dynamic perspective offered here suggests a possible supplementary explanation for the evident reduction in otoacoustic suppression caused by downsweeps at rates less than *r̂*_dc_ (▽ in the lower panel of Fig. 8). As argued above, the decrease in suppression at rates approaching *d̂* from below may reflect the increasing temporal contraction of the downswept suppressor as stimulus dispersion progressively counteracts the expansive dispersion produced by the traveling wave (cf. Charaziak, 2026). But it may also arise, at least in part, via a process of swept-tone self-suppression. Studies of the nonlinear temporal interactions between the responses to acoustic clicks have established that at any given cochlear location the suppression produced by a click, sweep, or other dynamic sound depends strongly on the relative timing among the frequency components of the suppressor and the suppressed (Kemp and Chum, 1980; Kapadia and Lutman, 2000; Verhulst *et al*., 2008; Charaziak *et al*., 2020). In the current context, the partial saturation of OHC transduction currents produced by a sweep creates a zone of suppression that moves along the cochlea with a velocity set by the sweep rate. Moving this zone with roughly the same speed and direction as the traveling wave would seem to create optimal conditions for sweep responses to *suppress themselves* via temporal suppression, reducing their own amplification as they propagate. Because the region of strongest suppression lies basal to the peak of the wave, the resulting “self-suppression” will be larger for downsweeps (which go with the flow, from base to apex) than for upsweeps (which travel in the opposite direction). Thus, by suppressing themselves, downsweeps become less effective maskers than upsweeps. The same reasoning implies that the SFOAE residuals produced by downsweeps will generally be smaller than those produced by upsweeps with the same power spectrum, consistent with the results shown in Fig. 8.

### C. Efferent feedback and other confounds

Because dispersive effects on the suppressor waveform have been shown to modulate the strength of mechanical suppression within the cochlea (Charaziak, 2026), our working hypothesis posits that OAE suppression residuals provide a noninvasive means of assessing the role of traveling-wave dispersion on psychophysical paradigms involving directional differences or other phase effects in masking. Note, however, that the specificity of OAE residuals as probes of mechanical dispersion would be compromised were their magnitudes substantially influenced by other mechanisms sensitive to sweep direction. The obvious possibilities here involve the modulation of cochlear gain and/or middle-ear transmission by feedback-based auditory reflexes (i.e., the medial olivocochlear efferent system and/or the middle-ear muscle reflex), either of which might, in principle, acquire directional dependence through entirely neural mechanisms (see Introduction). Although our protocols incorporated no direct blanket assessment of these possible effects, we suspect any efferent influences are secondary, for several reasons. First, analogous suppression results are seen in direct mechanical measurements in anesthetized animals (Charaziak *et al*., 2020; Charaziak and Altoè, 2023; Charaziak, 2026), where efferent effects are presumably small (Chambers *et al*., 2012). Second, when using Schroeder-phase complexes (centered at 6 kHz) as ipsilateral reflex elicitors, Wojtczak et al. (2015) found no consistent differences between efferent-induced changes in on-frequency ear-canal sound pressure produced by upward and downward sweeps. Finally, in a handful of our subjects we performed the control experiment of repeating the otoacoustic measurements with presentation of the Schroeder-phase suppressor moved to the contralateral ear. Although the residuals measured in this way were often above the measurement noise floor, they were generally at least 10–15 dB below the suppression residuals obtained when the experiment was performed monaurally. These results constitute the otoacoustic analogue of psychophysical experiments that looked specifically for directional masking differences mediated by central mechanisms (i.e., by presenting the signal and Schroeder-phase masker to opposite ears) and found little effect (Oxenham and Dau, 2001a).

The experiments reported here use the rate-dependence of otoacoustic suppression as a proxy measure for traveling-wave dispersion. As a result, our conclusions about the contributions of cochlear dispersion to directional effects in masking rely on the strength of the correlation between suppression and dispersion. Although demonstrated in mice using optical coherence tomography (Charaziak, 2024, 2026), the relationship between dispersion and mechanical (e.g., otoacoustic) suppression remains difficult to explore in humans. However, given that our data reveal a strong, albeit imperfect, correspondence between the rate tuning of masking and otoacoustic suppression, it seems incontrovertible that *something* correlated with mechanical suppression, and of peripheral origin, acts as a major controlling influence on masking. In all likelihood, this “something correlated with suppression” is simply cochlear traveling-wave dispersion, although other mechanisms surely contribute. Alternatively, of course, the correlate with mechanical suppression might be none other than suppression itself, by whatever processes it arises. If mechanical suppression of the signal by the masker does indeed play an important role in shaping the behavioral response, then current models of masking, which generally ignore the influence of suppression (Smith *et al*., 1986; Kohlrausch and Sander, 1995; Oxenham and Dau, 2001b, 2004), need revision.

### D. Implications of the dispersion formula

The quantitative success of our phenomenological expression for *d̂*(CF) [Eq. (1)] motivates an examination of its more qualitative predictions.^6^ For example, the formula [*d̂ ≈ c*_0_CF*/Q*_ERB_*N*_SFOAE_; see Eq. (1)] implies that the dispersion rate depends on stimulus intensity, since both the sharpness of tuning (*Q*_ERB_) and SFOAE delay (*N*_SFOAE_) depend, to different degrees, on level. More specifically, the formula predicts that *d̂* increases with sound level, since cochlear tuning and OAE delay both decrease. Outside the cochlear apex, these changes are inextricably complected with the basal spread of excitation (e.g., decrease in best frequency) that occurs when the amplifier gain decreases. Indeed, any manipulation that reduces the relative contribution of active gain to the mechanical response (e.g., hearing loss) will tend to increase the value of *d̂*. Our results suggest that increases in *d̂* will then shift the rate tuning of the directional difference curves to higher sweep rates. Depending on the value of the reference rate relative to the corresponding value of *r̂*_dc_, and all other things being equal, a shift in rate tuning can either decrease or increase the magnitude of the directional difference. Thus, experimental manipulations that appear to augment or diminish observed directional effects—such as changes in sound level or the presence of hearing loss (e.g., Carlyon and Datta, 1997; Summers and Leek, 1998)—may be acting sub rosa by shifting the tuning curve to the left or to right along the rate axis.

Although the mechanical and neural processes that shape these sweep responses at various levels of the auditory system are perhaps most definitively explored in animal models, our results suggest that the design and interpretation of such studies should not be naively translated across species. On this point, Eq. (1) for *d̂* can be used not only to estimate both how the dispersion rate varies with CF (or with sound level) but also how it varies from one species to the next. For example, the formula predicts that at any given CF, animals whose mechanical tuning is broader and whose emission delays are shorter (say, by factors of 2–3 in each case) will have significantly higher dispersion rates (here, by factors of 4–9). (For simplicity, this example calculation ignores likely species differences in CF_a_*_|_*_b_, the location of the apical-basal transition.) Thus, like otoacoustic delays and the sharpness of cochlear tuning (Shera and Guinan, 2003; Shera *et al*., 2002, 2010; Joris *et al*., 2011; Bergevin *et al*., 2015; Sumner *et al*., 2018; Verschooten *et al*., 2018), traveling-wave dispersion rates *d̂* appear to differ significantly across species (cf. Charaziak, 2026). Indeed, Eq. (1) implies that dispersion rates vary across species precisely *because* tuning and delay do so also. Consequently, sweep rates that yield sizable directional differences in one species (e.g., humans) may have little effect in another. Just as ascertaining whether a particular stimulus is exciting the tip or the tail of an auditory-nerve fiber or other tuned neuron, knowing where any given stimulus sweep (or Schroeder-phase complex) lies along the relevant rate tuning curve may be critical for interpreting the results.

## Acknowledgments

We thank Ping Luo for engineering assistance and Alessandro Altoè for many helpful comments and discussions. Supported by the National Institutes of Health Grant Nos. T32 DC009975 (USC Hearing & Communication Neuroscience Training Program), F32 DC021862 (WBS), K99/R00 DC016906 (KKC), and R01 DC003687 (CAS).

## Appendix: Formula for the Dispersion Rate

To obtain an estimate of the local dispersion rate (*d̂*) and its variation with CF, we approximate the effective glide slope using the simple ansatz

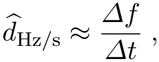

where *Δf* is the change in instantaneous frequency during the relevant portion of the glide, *Δt* is the corresponding time interval, and the subscript (Hz/s) indicates the units. To relate *Δf* and *Δt* to measurable quantities, we approximate their values using equations connecting bandwidth and delay derived for the gammachirp filter (Irino and Patterson, 2001, 2006). The gammachirp is a time-domain, level-dependent auditory filter model that extends the gammatone filter by adding a chirp-like, frequency-modulated carrier (Irino and Patterson, 1997). We follow convention and denote the standard gammachirp parameters using the symbols *{b, c, n}*.^7^

We start the derivation by assuming that the relevant portion of the glide occurs during the time interval [*α,* 1] *τ̂*_group_, where *α* is a constant (0 *< α <* 1) and *τ̂*_group_ is the group delay at the spectral peak of the filter. Thus, *Δt* = (1 *− α*)*τ̂*_group_. During this time interval the instantaneous frequency of the gammachirp changes by an amount

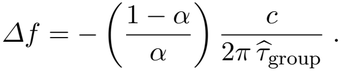

Since *τ̂*_group_ = *n/*(2*πb* ERB) this becomes

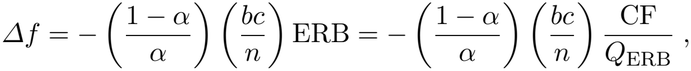

where *Q*_ERB_ = CF/ERB. If we take *τ̂*_group_ proportional to SFOAE group delay, so that *τ*_SFOAE_ = *β τ̂*_group_, then *Δt* = (1 *− α*)*τ*_SFOAE_*/β* and *d̂*_Hz_*_/_*_s_ can be written in the form

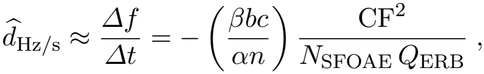

where *N*_SFOAE_ = *τ*_SFOAE_ CF is SFOAE delay in cycles of CF. If we express *Δf* in octaves, the dispersion rate becomes

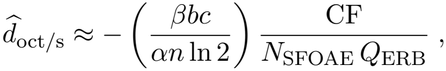

where we have assumed that *Q*_ERB_ *≫* 1 to approximate the value of the logarithm. Defining *c*_0_ = *−βbc/*(*αn* ln 2) yields the formula given in the text. Assuming that *β ≈* 1.7 (Shera *et al*., 2008; Charaziak and Shera, 2021) and that *α* is somewhere on the range *α ∈* [1/4, 3/4] yields *c*_0_ *∈* [4.9, 14.7],^8^ where we have adopted rough but representative values for the gammachirp parameters (*{b, c, n} ≈ {*2, −3, 4*}*). Finally, taking *Q*_ERB_ *≈* 12.7 and *N*_SFOAE_ *≈* 11 at 1 kHz in humans (Shera *et al*., 2002) yields dispresion rates *d̂*_oct_*_/_*_s_ *∈* [35, 105] oct/s.

To obtain the quality factors (*Q*_ERB_) of human cochlear tuning at frequencies other than 1 kHz, we rely on noninvasive estimates obtained by using the equation

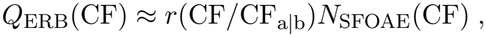

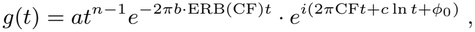

where *t >* 0 is the time; *a* is the amplitude; *n* is the order of the Gamma function; *b* is the bandwidth factor; ERB(CF) is the equivalent rectangular bandwidth at characteristic frequency CF; *c* is the chirp factor that controls the frequency modulation; and *ϕ*_0_ is the initial phase (Irino and Patterson, 1997). The instantaneous frequency is seen to be

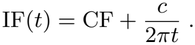

Upward glides such as those found in the base of the cochlea imply that *c <* 0.

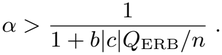

The parameter values used in the text imply that *α >* 0.05.

where the function *r*(CF/CF_a_*_|_*_b_) is the “tuning ratio” that relates the sharpness of tuning to SFOAE delay (Shera *et al*., 2010). We estimate its value in humans by averaging the tuning ratios for cat, guinea pig, and chinchilla (Joris *et al*., 2011). The normalization factor CF_a_*_|_*_b_ that appears in the functional argument is the species-dependent location of the apical-basal transition. With this subsitution, the dispersion rate becomes

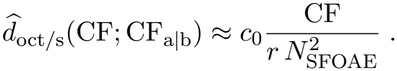

Interestingly, an identical formula (with *c*_0_ = 8/(√π ln 2) *≈* 6.5) was obtained previously when using hand-waving arguments to estimate the group velocity of the traveling wave at its peak (Shera, 2024).

## Footnotes

1 Interestingly, upsweeps are generally reported as having a higher perceived pitch than downsweeps (Brady *et al*., 1961), as if listeners give more perceptual weight to the end of the sweep than to the beginning.

2 A preliminary version of this work (Salloom *et al*., 2024) was presented at the 15th International Mechanics of Hearing Workshop (MoH2024) held in Ann Arbor, Michigan.

3 For this reason, upward sweeps are often referred to as “Schroeder-negative” (−Schr) and downward sweeps as “Schroeder-positive” (+Schr). Not being trained as audiologists, we are invariably confused by the pairing of negative with up and positive with down. We therefore settle for calling them up-sweeps and down-sweeps, respectively.

4 In general, the “suppressor” not only reduces the emission magnitude but also changes its phase. The suppression residual is thus obtained as a vector difference in the complex plane and captures both of these nonlinear mechanical effects.

5 Although we focus here on the consistent trends evident in the pooled data, individual masking and suppression curves also manifest idiosyncratic shapes and microstructural details that are highly reproducible in motivated and quiet subjects. It would be nice to understand the origin of those features.

6 We are mindful here, as Weinberg (1993) notes, that often “our mistake is not that we take our theories too seriously, but that we do not take them seriously enough.”

7 The complex form of the analytic gammachirp is given by

8 Note that for upward glides (*c <* 0), the constraint that *Δf <* CF requires

## Notes

### Competing Interest Statement

The authors have declared no competing interest.

