## Supplemental Information for "Otoacoustic Suppression Probes the Origin of Directional Asymmetries in Swept-Frequency Masking"

apg.mechanicsofhearing.org

### I. Related Behavioral Studies

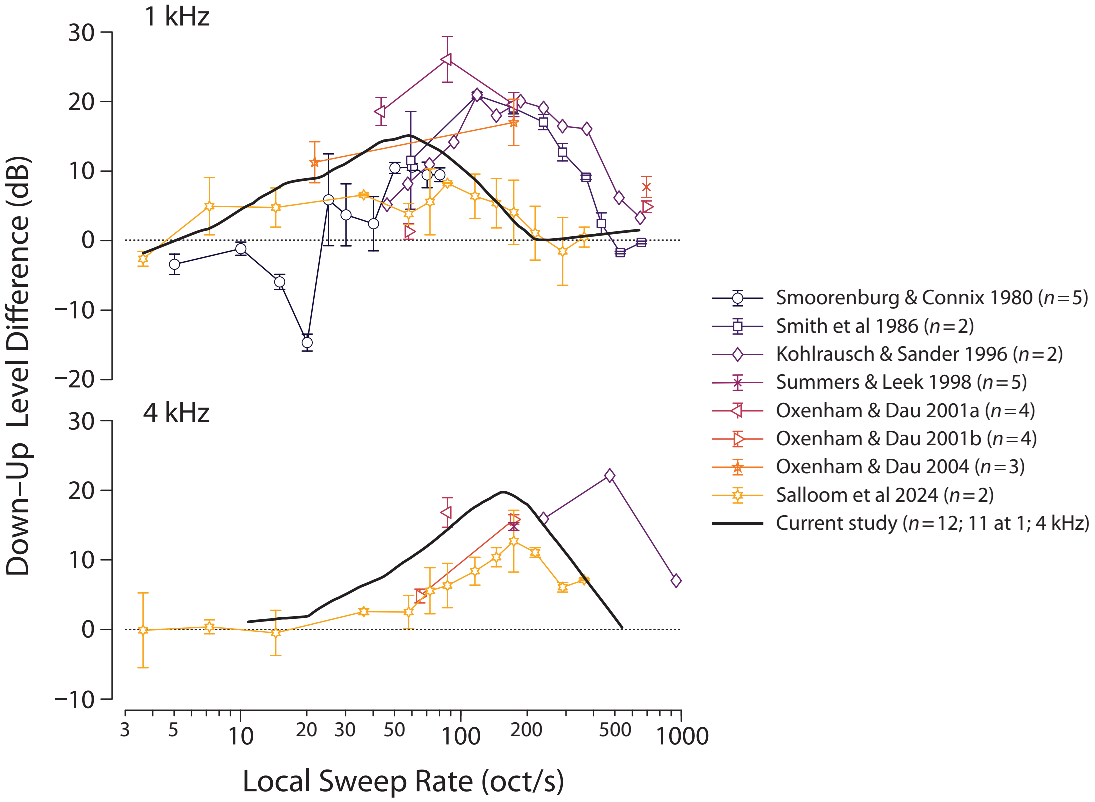


**Figure S1:** Rate dependence of directional masking-level difference curves (downward minus upward) culled from the literature at test frequencies of 1 and 4 kHz. When present, error bars give the standard errors of the mean. Data from the current study (black lines) are represented by the loess trend lines from Fig. 5 in the main text; the data from other studies are indicated by unique colors and symbols given in the legend.

Figure S1 shows behavioral directional-difference tuning curves at 1 and 4 kHz culled from relevant prior studies we identified by tiring if not exhaustive search. As in the current study, the studies represented here measured the effects of masker sweep direction and rate on detection of a tonal signal at approximately 1 and/or 4 kHz. Despite important differences in methodology across studies (see Table SI), the data share obvious trends. With only a handful of exceptions, upward sweeps are more effective maskers than downward sweeps, resulting in predominantly positive directional masking differences.[1] Furthermore, the data from those studies that examined a wider range of sweep rates (Smith et al. 1986, Kohlrausch and Sander 1996, Salloom et al. 2024, current study) exhibit a broadly similar bell-shaped pattern peaking at intermediate rates and with the slowest and fastest sweep rates producing little or no directional masking effect. Unfortunately, the methodological diversity makes it difficult to interpret differences between the studies. The number of sweep rates tested varies considerably (some tested only 1–3), often making it difficult to discern reliable patterns. Although some studies measured up/down masking at both test frequencies (Kohlrausch and Sander 1996, Summers and Leek 1998, Oxenham and Dau 2001a,b), there are

[1] In one study (Smoorenborg and Coninx 1980), the usual directional dependence is idisosyncratically reversed at low rates (i.e., the downswept masker is anomalously more effective than the upswept masker).

generally fewer data at 4 kHz than at 1 kHz. Interestingly, the masking patterns of multiple studies appear similar to our own data but with rate tuning shifted rightward toward faster sweep rates (Smith et al. 1984, Kohlrausch and Sander 1995, Oxenham and Dau 2001a,b, 2004). Although targeted experiments are necessary to establish the origin and significance of these disparities, differences in the protocols used to measure masked thresholds are obvious candidates. Of the many differences reviewed below, the significant variations in presentation level are, we suspect, likely among the most consequential.

#### A. Methodological differences

Table SI summarizes pertinent details of the signal/masker characteristics and the methodology used in the studies. All but two of the studies employed Schroeder-phase harmonic complexes with curvature parameter $|C| = 1$. Smoorenburg and Connix (1980) used exponential sweeps, and in our preliminary study (Salloom et al. 2024), we used periodic frequency sweeps constructed in the time domain by modulating the frequency of a sinusoid using a linear ramp (e.g., Christensen et al. 2019). Schroeder-phase complexes and linear frequency sweeps have subtle differences. Periodic linear sweeps have flat temporal envelopes and well-defined instantaneous frequencies but slightly uneven frequency spectra; Schroeder-phase complexes have flat frequency spectra but modulated temporal envelopes (even at full duty cycle, $|C| = 1$) as well as somewhat irregular instantaneous frequencies. In addition, each of the two sweep types suffers from potentially troublesome artifacts arising from the manner of its construction (Altoè 2026). Schroeder-phase complexes produce perceptible “edge tones” because the frequency components at the sharp upper and lower spectral edges of the complex have poorly defined group delays and are therefore not well localized in time. Periodic linear sweeps have a different problem: the sudden change in their instantaneous frequency at the beginning of each sweep period produces a “click-like” sensation. Despite these differences, our limited comparison data suggest that the two sweep types yield similar results.

Across studies, masked thresholds were determined using one of two level-tracking approaches: (i) fixing the signal level while varying the masker level, or (ii) fixing the masker level while varying the signal. The various tracking procedures create inherent discrepancies in overall sound levels, discrepancies that are only compounded by the wide variety of signal and masker levels employed. If directional rate tuning depends on the nonlinear response characteristics of the basilar membrane (such as its mechanical gain), then differences in presentation level are likely to produce sizable effects (see the Discussion in the main text; see also Summers and Leek 1998). As a simple example interpreted in the filterbank mode, the presentation levels of signal and masker will help determine the number of masker components that fall within the bandwidth of the relevant “auditory filter” at the signal-frequency place. As the putative filter broadens at higher sound levels, a larger number of masker components can interact within a channel and affect the degree of signal masking (Shen and Lentz 2009).[2] The bandwidth of the masker relative to the signal frequency can also influence the directional tuning (Carlyon and Datta 1997), an effect that presumably interacts with stimulus intensity (Shen and Lentz 2009). Many of these complications are present in the studies shown in Fig. S1, some of which even varied the bandwidth of the masker to alter the sweep rate (Smoorenborg and Connix 1980, Oxenham and Dau 2001b). Finally, because up-down differences have traditionally been interpreted as a monaural, within-channel cochlear effect (Oxenham and Dau 2001b), it is unclear whether bilateral, diotic presentation (Smoorenborg and Connix 1980, Smith et al. 1985, Kohlrausch and Sander 1996) influences the direction- and rate-dependent masking patterns.

[2] As discussed in the main text, increases in sound intensity may also shift the rate tuning of the directional differences to higher values.

| Study | Sweep Type | Signal Frequency; Duration | Masker Bandwidth; Duration | Stimulus Levels | Threshold Tracking | Variable | Presentation Mode |
| --- | --- | --- | --- | --- | --- | --- | --- |
| Smoorenburg and Coninx 1980 | Exponential | 1 kHz; 10 ms | At slowest rate: 841–1189 Hz, at fastest: 62.5 Hz–16 kHz; 100 ms | Masker at 50 dB SL (re 1 kHz tone threshold) | Signal tracked, masker fixed | Varied BW | Diotic masker and signal |
| Smith et al. 1986 | Schroeder ($\lvert C \rvert = 1$) | 1.1 kHz; 260 ms | Fixed 0.2–2 kHz; 500 ms | Masker at 65 dB SPL (components 46.4–56.6, depending on $f_0$) | Signal tracked, masker fixed | Varied $f_0$ | Diotic masker and signal |
| Kohlrausch and Sander 1995 | Schroeder ($\lvert C \rvert = 1$) | 1.1, 4.4 kHz; 260 ms | At 1.1 kHz: 0.2–2 kHz, at 4.4 kHz: 0.8–8 kHz; 320 ms | At 1.1 kHz: masker at 70 dB SPL (components 56.4–62.2); At 4.4 kHz: masker at 75 dB SPL (components 55–66.5) | Signal tracked, masker fixed | Varied $f_0$ | Diotic masker and signal |
| Summers and Leek 1998 | Schroeder ($\lvert C \rvert = 1$) | 1, 4 kHz; 260 ms | 0.2–5 kHz; 460 ms | Signal at 60 dB SPL | Masker tracked, signal fixed | Fixed $f_0$ | Monaural |
| Oxenham and Dau 2001a | Schroeder ($\lvert C \rvert = 1$) | 1, 4 kHz; 260 ms | NB: $[0.8, 1.2] \times f_{\text{test}}$, BB: 0.2–5 kHz; 320 ms | NB masker at 73 dB SPL, BB at 77 dB (components ∼60) | Signal tracked, masker fixed | Varied BW | Monaural |
| Oxenham and Dau 2001b | Schroeder ($\lvert C \rvert = 1$) | 1, 4 kHz; 260 ms | $[0.4, 1.6] \times f_{\text{test}}$; 320 ms | Masker at 75 dB SPL (components ∼64) | Signal tracked, masker fixed | Varied $f_0$ | Monaural |
| Oxenham and Dau 2004 | Schroeder ($\lvert C \rvert = 1$) | 1 kHz; 260 ms | $[0.4, 1.6] \times f_{\text{test}}$; 320 ms | Masker at ∼93 dB SPL (components 73–82) | Signal tracked, masker fixed | Varied $f_0$ | Monaural |
| Salloom, Shera and Charaziak 2024 | Linear | ∼1, ∼4 kHz; 120 ms | $[0.4, 1.6] \times f_{\text{test}}$; 480 ms | Signal at 20 dB SL | Masker tracked, signal fixed | Varied $f_0$ | Monaural |
| Current study | Schroeder ($\lvert C \rvert = 1$) | ∼1, ∼4 kHz; 120 ms | $[0.4, 1.6] \times f_{\text{test}}$; 480 ms | Signal at 20 dB SL | Masker tracked, signal fixed | Varied $f_0$ | Monaural |

**Table SI:** Stimulus characteristics and methodological details for the behavioral masking studies represented in Fig. S1. Abbreviations: NB, narrowband; BB, broadband; SL, sensation level.

### II. Linear Mixed-Effects Modeling

The pattern of our results renders statistical modeling nearly superfluous, since the principal conclusions are evident by examining the figures, supplemented with the non-parametric tests summarized by the confidence interals reported in Table II. Nevertheless, for the sake of due diligence, and to probe for patterns we might have missed, we employed more traditional statistical modeling to corroborate results obtained with fewer assumptions. We used separate linear mixed-effect models (LME models) to determine whether the independent variables of TestFrequency (categorical variable; 2 levels; 1 and 4 kHz), MeasurementType (categorical variable; 2 levels; behavioral and otoacoustic), and their interaction, predicted dependent variables representing quantified features of the directional tuning curves (peak magnitude $\widehat{A}_{\mathrm{dc}}$, characteristic sweep rate $\widehat{r}_{\mathrm{dc}}$, and quality factor $Q_{\mathrm{dc}}$) obtained from the masking and suppression experiments. To account for repeated observations within subjects and inter-subject variability, Subject was included as a random intercept. The models were designed to evaluate possible similarities and differences in the directional tuning characteristics of masking and suppression, often measured in the same individuals, while allowing for between-subject differences in baseline levels (e.g., quiet threshold). These analyses resulted in fixed-slope, random intercept LME model equations with Wilkinson form

$$\mathrm{DV} \sim \mathrm{TestFrequency} \times \mathrm{MeasurementType} + (1 \mid \mathrm{Subject})\ ,$$

where DV is the dependent variable being examined ($\mathrm{DV} \in \{\ln \widehat{A}_{\mathrm{dc}}, \ln \widehat{r}_{\mathrm{dc}}, Q_{\mathrm{dc}}\}$). Note that to help equalize the variance (and to maintain consistency with the axes on which the data are displayed; see Figs. 6 and 7), the values of $\widehat{A}_{\mathrm{dc}}$, $\widehat{r}_{\mathrm{dc}}$, and their respective uncertainties were log-transformed prior to fitting. Here, a significant main effect of TestFrequency would indicate differences in values between 1 and 4 kHz, independent of MeasurementType. Similarly, a significant main effect of MeasurementType would indicate differences between the behavioral and otoacoustic results, independent of TestFrequency; a significant interaction would indicate that the differences depend on TestFrequency.

#### A. Executive summary

Although differing in some details from the paired tests implied by the confidence intervals given in Table II, the results from LME modeling generally corroborate the trends evident in the Table and the figures. For example, TestFrequency (1 vs 4 kHz) is identified as a significant predictor of both the characteristic sweep rate $\widehat{r}_{\mathrm{dc}}$ and the quality factor of tuning $Q_{\mathrm{dc}}$, but not the peak magnitude $\widehat{A}_{\mathrm{dc}}$. Likewise, MeasurementType (behavioral vs otoacoustic) is a significant predictor of $\widehat{A}_{\mathrm{dc}}$ and $\widehat{r}_{\mathrm{dc}}$ but not of $Q_{\mathrm{dc}}$. Both $\widehat{r}_{\mathrm{dc}}$ and $Q_{\mathrm{dc}}$ showed significant interactions between MeasurementType and TestFrequency. In all cases, between-subject differences account for little additional variance in the observed outcomes.

#### B. Details

The LME modeling and subsequent inferential analyses were conducted using the `fitlme`, `anova`, and `compare` functions in MATLAB's Statistics and Machine Learning Toolbox (Mathworks, Natick, MA). The `fitlme` function uses restricted maximum likelihood estimation to fit the LME model, which is commonly used to obtain less biased estimates of variance components in mixed-effects models (Patterson and Thompson 1971). Statistical inferences regarding fixed effects in the model were evaluated using marginal $F$-tests determined by the residual method, as implemented in the `anova` function. The significance of the random (Subject-level) effects was evaluated by comparing the model to one constructed without the Wilkinson “(1 | Subject)” term using the `compare` function. All fitting was performed using observation weights proportional to the inverse square of the relevant uncertainty (cf. Figs. 6 and 7). In the following summaries, the weighted mean values and their 95% confidence intervals from Table II are included to facilitate interpretation of the model outcomes.

**Peak magnitudes.** For $\widehat{A}_{\mathrm{dc}}$, MeasurementType (behavioral vs otoacoustic) was a significant predictor of the variation in the data ($F_{(1,40)} = 65$, $p \ll 0.0001$, $\eta^2 = 0.62$), whereas neither TestFrequency ($F_{(1,40)} = 2.8$, $p = 0.1$, $\eta^2 = 0.06$) nor its interaction with MeasurementType ($F_{(1,40)} = 1$, $p = 0.3$, $\eta^2 = 0.02$) reached statistical significance ($p > \alpha$ with $\alpha = 0.05$). The weighted mean $\widehat{A}_{\mathrm{dc}}$ values (and their 95% CIs) were 13.9 (12.0–17.4) dB at 1 kHz and 19.6 (17.9–21.0) dB at 4 kHz for the behavioral measurements, and 3.16 (2.11–4.15) dB at 1 kHz and 3.80 (3.25–4.80) dB at 4 kHz for the otoacoustic measurements. The non-overlapping confidence intervals in the behavioral weighted means at 1 and 4 kHz hint at a frequency dependence in the behavioral data that does not reach significance in the LME model. Including Subject-level random effects accounted for little additional variance.

**Quality factors.** For $Q_{\mathrm{dc}}$, TestFrequency ($F_{(1,40)} = 22$, $p < 0.0001$, $\eta^2 = 0.36$) was a significant predictor of the variance. Although MeasurementType ($F_{(1,40)} = 3.5$, $p = 0.07$, $\eta^2 = 0.08$) was less relevant, its interaction with TestFrequency proved significant ($F_{(1,40)} = 11.7$, $p < 0.002$, $\eta^2 = 0.23$). These results corroborate the findings from Table II, where the weighted mean $Q_{\mathrm{dc}}$ values are given as 1.90 (1.80–2.06) at 1 kHz and 2.57 (2.31–2.84) at 4 kHz for the behavioral measurements, and 2.15 (2.08–2.30) at 1 kHz and 2.28 (2.02–2.63) at 4 kHz for the otoacoustic measurements. The model comparision found no compelling evidence that adding Subject-specific intercepts improves the model.

**Characteristic rates.** For $\widehat{r}_{\mathrm{dc}}$, both TestFrequency ($F_{(1,40)} = 66$, $p \ll 0.0001$, $\eta^2 = 0.62$) and MeasurementType ($F_{(1,40)} = 18$, $p = 0.0001$, $\eta^2 = 0.31$), as well as their interaction ($F_{(1,40)} = 8.4$, $p = 0.006$, $\eta^2 = 0.17$), were statistically significant predictors. The weighted mean $\widehat{r}_{\mathrm{dc}}$ values were 41.6 (37.8–48.0) oct/s at 1 kHz and 129 (122–141) oct/s at 4 kHz for the behavioral measurements, and 68.6 (60.6–78.0) oct/s at 1 kHz and 147 (132–171) oct/s at 4 kHz for the otoacoustic measurements. Thus, the paired comparison implicit in the confidence intervals reported in Table II corroborates the interaction, finding a significant difference between the behavioral and otoacoustic data at 1 kHz but not at 4 kHz. Subject-level differences contributed little to the variance.

#### C. Limitations

Possible limitations of the linear mixed-effects modeling and related statistical analyses should be considered when interpreting the results. Although our sample sizes are larger than those of many related behavioral studies (see Fig. S1), they remain modest and limit the accuracy and power of any statistical estimates. We are fortunate that our principal conclusions do not greatly depend upon them. An advantage of linear mixed-effects modeling is its ability to accommodate unbalanced datasets by allowing subjects to contribute available data without requiring completion of every experimental condition. Nevertheless, incomplete participation (see Footnote 4) reduces the amount of information available for parameter estimation and may reduce sensitivity for detecting small effects relative to a fully balanced design.
